# Serotonergic modulation of neuropeptide Y neurons in the auditory midbrain

**DOI:** 10.64898/2026.12.21.775293

**Authors:** Wenicios Ferreira Chaves, Maria Rosa Carrasco, Zoya Nazir, Subham Nag, Marina Augusto Silveira

## Abstract

Centralized neuromodulatory systems can influence auditory processing through a feedback mechanism in which changes in external stimuli influence how neurons encode sound. The inferior colliculus (IC) is a major hub in the central auditory pathway and a target of serotonergic projections from the dorsal raphe nuclei. In the IC, serotonin largely influences how neurons respond to sound in different behavioral contexts. However, which classes of IC neurons respond to serotonin and which serotonin receptor subtypes they express remain unknown. Neuropeptide Y (NPY) is a major class of GABAergic neurons in the IC and, to date, the only marker to identify a class of IC GABAergic neurons. We hypothesized that serotonin modulates NPY neurons. To test this hypothesis, we performed whole-cell patch-clamp recordings in brain slices targeted to IC NPY neurons identified in the NPY-hrGFP mouse line. Puff application of serotonin showed that NPY neurons are largely depolarized by serotonin. Next, we used selective antagonists to determine which receptors contribute to serotonin-induced depolarization. We found that the serotonin receptor subtypes 5-HT2_A_ and 5-HT2_C_ are major contributors to the serotonin-induced depolarization of NPY neurons. These results were validated by complementary in situ hybridization, showing that NPY neurons express mRNA for the *Htr2a* and *Htr2c* receptor subunits. Furthermore, serotonin decreased the frequency of miniature excitatory postsynaptic currents onto NPY neurons but did not affect inhibitory inputs. Together, our data show that serotonin strongly modulates NPY neurons, likely influencing auditory processing by increasing the excitability of NPY neurons.

**New & Noteworthy:** Serotonin modulates how neurons in the auditory midbrain respond to sound. Serotonergic signaling is thought to convey information about social context, thereby adjusting the gain of auditory responses. However, the cellular mechanisms underlying this modulation and the neuronal populations involved remain poorly understood. Here, we show that serotonin increases the excitability of a subset of GABAergic neurons that express neuropeptide Y (NPY). As a result, serotonergic signaling likely alters how NPY neurons encode auditory stimuli.

## Introduction

Canonical neuromodulatory systems originate in small, discrete nuclei and send widespread projections throughout the brain^1–3^. One major neuromodulator is serotonin, which is produced mainly by neurons in the dorsal raphe nucleus that project to nearly every region of the brain^4–6^. The net effect of serotonin depends on serotonin receptor subtypes and the cell types that express them, influencing the function and organization of neuronal circuits. Serotonin modifies neuronal activity by binding to a family of receptors, including G-protein-coupled receptors and ligand-gated ion channels^7^. Dysfunction in the serotonin system has been related to pathological conditions such as anxiety^8^, depression^9^, Alzheimer’s disease^10^ as well as auditory disorders such as tinnitus ^8,11^ and hyperacusis^12^.

Serotonergic neurons densely innervate the central auditory system, including the inferior colliculus (IC)^13^. The IC is the midbrain hub of the central auditory system, integrating nearly all ascending auditory information and projecting extensively to the thalamo-cortical system^14^. The IC plays critical roles in sound processing, including encoding rapid frequency changes, sound localization cues, and conspecific vocalizations^15,16^. Previous studies have shown that serotonin heterogeneously influences how IC neurons respond to sound^17,18^. Serotonin can enhance or decrease firing rate in response to sound, narrow or broaden frequency tuning, and increase or decrease sound-evoked first-spike latency^17,18^. Serotonergic innervation of the IC decreases with social isolation, whereas IC serotonin levels rise during social interaction, suggesting that serotonin may link social context to changes in auditory processing^19^.

Despite these major functions of serotonin, the distribution of serotonin receptors in the IC was not described until recently. In our recent study, we found that GABAergic IC neurons primarily express excitatory serotonin receptors ^20^. In contrast, glutamatergic IC neurons primarily express inhibitory serotonin receptors, suggesting a net inhibitory effect of serotonin in the IC^20^. However, the IC contains multiple types of GABAergic neurons that likely have different functions^21,22^. To date, the only molecular marker for a class of GABAergic IC neurons is neuropeptide Y (NPY)^23^. NPY neurons are stellate GABAergic neurons that send long-range inhibitory projections to the auditory thalamus ^23^. Because these co-express GABA and NPY, serotonergic modulation may influence NPY signaling, amplifying neuromodulatory effects. Here we test the hypothesis that IC NPY neurons are modulated by serotonin. To test this hypothesis, we performed in situ hybridization and brain slice electrophysiology targeting recordings to NPY neurons identified in the NPY-hrGFP mouse. We found that NPY neurons primarily express the excitatory serotonin receptors *Htr2a* and *Htr2c*, and that serotonin strongly depolarizes their membrane potential. Furthermore, serotonin increases the frequency of excitatory inputs to NPY neurons without affecting inhibitory inputs. Together, our data suggest that serotonergic signaling modulates the excitability of a class of principal GABAergic IC neurons, likely influencing how NPY neurons encode auditory stimuli.

## Materials and Methods

### Animals

All experiments performed in this study were previously approved by the University of Texas at San Antonio’s IACUC and conducted in accordance with the National Institutes of Health’s Guide for the Care and Use of Laboratory Animals (approval MU-RA132). All mice had free access to food and water and were housed on a 12 h light/dark cycle. C57BL/6J mice (strain #000664) aged P40 were used for *in situ* hybridization. NPY-hrGFP mice (B6.FVB-Tg(Npy-hrGFP)1Lowl/J; strain #006417) were used for the cell-targeted electrophysiological recordings. Mice were obtained from The Jackson Laboratory. All experiments were performed in mice on postnatal days (P) 21-62 to avoid age-related hearing loss associated with the *Cdh23^ahl^* mutation in the C57BL/6J background ^24,25^. Mice of either sex were used for all experiments.

### In situ hybridization assay and analysis

*In situ* hybridization was performed using the RNAscope Multiplex Fluorescence V2 Kit (Advanced Cell Diagnostics, catalog number #320850)^26^. The assay was performed according to the manufacturer’s user guide and as previously described in our studies^20,27,28^. Mice were anesthetized with isoflurane. Brains from male (n=2) and female (n=2) mice were quickly dissected, immediately frozen on dry ice, and stored at -80°C until the day of slicing. Brains were equilibrated at -20°C before slicing. Coronal sections containing the IC (15 μm) were collected, mounted on electrostatically treated adhesive slides (Superfrost Plus, Fisher Scientific, catalog #220372246), and stored at -80°C until the assay. The tissue was fixed in a pre-chilled 10% neutral-buffered formalin (Sigma-Aldrich, catalog #HT501128) for 1 h, followed by dehydration in increasing concentrations of ethanol. Barriers were drawn around each section using the ImmEdge Hydrophobic Barrier pen (Vector Laboratories, catalog #H-4000). Endogenous peroxidase activity was blocked with hydrogen peroxide for 15 min at room temperature. Tissue permeability to probes was enhanced by using protease IV for 15 min at room temperature. We then performed all subsequent steps at 40°C. To determine which serotonin receptors are expressed by *Npy* neurons, we used the following combination of probes: (1) *Npy, Htr2a, and Ht2c* and, (2) *Npy, Htr3, and Htr7*. Positive and negative control probes were provided by the manufacturer. Positive control probes labeled housekeeping genes, while negative control probes targeted the bacterial *DapB* gene. All probes, positive controls, and negative controls were incubated for 2 h, followed by the amplification (AMP 1–3) step. Fluorescent signals were developed using the appropriate Horsedish Peroxidase, and Opal dyes (1:1000) were assigned for each channel: *Npy* was identified by Opal 520 (Akoya Bioscience, catalog #FP1497001KT), *Htr2c and Htr7* expression were identified by Opal 570 (Akoya Bioscience, catalog #FP1488001KT), and *Htr2a* and *Htr3a were* identified by Opal 690 (Akoya Bioscience, catalog #FP1487001KT). Nuclei were stained with DAPI. Slides were mounted using ProLong Gold antifade mounting medium (Fisher Scientific, catalog #P36934) followed by a coverslip. Images were collected using a Zeiss 710 confocal microscope up to two weeks after the assay. Representative sections from one of the caudal, medial, and rostral lobes of IC from each mouse were imaged using a 40x objective at 1-4 μm depth intervals. Representative images illustrating colocalization were acquired at 63x magnification.

Quantification was performed manually by two independent researchers using QuPath 0.6.0. The central nucleus of the IC (ICc) and the dorsal and lateral cortex of the IC (ICd + ICl, here called ICx) subdivisions were identified using a separate tissue series stained for GAD67 and GlyT2 protein^20,23,29^. First, we counted *Npy+* cells, considering only those with *Npy* and *DAPI* overlap as positive. Next, we counted *Npy^+^* cells expressing *Htr2a*, *Htr2c*, or both mRNAs. We applied the same procedure to the *Htr3a* and *Htr7* probes. A minimum of three puncta were used to consider a cell positive for that gene. Since we found that the expression of *Htr3a* in the IC is low and this contradicts previous electrophysiological studies^30,31^, we used slices from the hippocampus as our positive control in which the expression of *Htr3a* has been validated ^32^.

### Brain slice preparation

To determine how serotonin receptors modulate the activity of NPY neurons in the IC, we performed whole-cell patch-clamp recordings in brain slices from NPY-hrGFP mice of both sexes aged P21-62. Mice were anesthetized with isoflurane and immediately decapitated. The brain was quickly dissected in aCSF containing (in mM): 125 NaCl, 12.5 glucose, 25 NaHCO3, 3 KCl, 1.25 NaH2PO4, 1.5 CaCl2, 1 MgSO4, 3 sodium pyruvate, and 0.40 L-ascorbic acid, previously bubbled to pH 7.4 with 5% CO_2_ in 95% O_2_ for at least 30 min at 34 °C. Coronal IC slices (200 μm) were obtained using a vibrating microtome (7000SMZ-2, Campden Instruments). Before the recordings, slices were incubated in aCSF bubbled with 5% CO_2_ in 95% O_2_ for 30 min at 34°C and then maintained at room temperature. All the reagents were obtained from Thermo Fisher Scientific.

### Brain slice electrophysiology

Recordings were performed in brain slices continuously perfused with aCSF bubbled with 5% CO_2_ in 95% O_2_ (at a rate of ∼2mL/min). The temperature in the recording chamber was maintained at 34°C using an automatic temperature controller (TC324C, Warner Instruments). Recordings were performed only in cells expressing hrGFP, identified by epifluorescence microscopy (Olympus BX51WI). Recording pipettes (resistances: 3 – 6 MΩ) were pulled in a micropipette puller (P-1000, Sutter Instrument) using borosilicate glass capillaries (outer diameter 1.5 mm, inner diameter 0.86 mm; catalog #BF150-86–10, Sutter Instrument). The recording pipettes were filled with internal solution (in mM): 115 K-gluconate, 7.73 KCl, 0.5 EGTA, 10 HEPES, 10 Na2-phosphocreatine, 4 MgATP, 0.3 NaGTP, and 0.1% biocytin (w/v). We adjusted the pH to 7.3 with KOH and the osmolality to 290 mmol/kg with sucrose.

Whole-cell current and voltage clamp recordings were performed using a dPatch patch clamp amplifier (Sutter Instrument). Data were acquired using Sutter Patch software (Sutter Instrument), low-pass filtered at 10 kHz, and sampled at 50 kHz. In current clamp, pipette capacitance and series resistance were corrected using bridge balance. Pipette capacitance and series resistance compensation were applied in voltage clamp recordings using 75-98 % correction. Recordings in which the series resistance was >25 MΩ were excluded. All membrane potentials were corrected post hoc to a liquid junction potential of 11 mV.

Input resistance was measured at the peak (R_pk_) and steady-state (R_ss_) by applying a series of 100 ms current steps in 10 pA increments that hyperpolarized the membrane potential below rest to < −100 mV. The peak and steady-state voltage changes were measured in all responses and used to generate voltage versus current plots. R_pk_ and R_ss_ were calculated based on the slope of a linear regression. To determine the presence of I_h_ current, the voltage sag ratio was calculated (steady-state/peak). Depolarizing currents were presented to calculate the spike frequency adaptation ratio (SFA).

### Serotonin application and data analysis

Except for the experiment in which we determined the effect of serotonin on miniature postsynaptic currents (mPSCs), we puff-applied serotonin (serotonin hydrochloride, catalog #B21263.03, Thermo Fisher Scientific). We used a puffer pipette identical to our recording pipette. The puffer pipette was filled with serotonin either 30 ^33^or 300 μM^34^ diluted in aCSF and connected to a picospritzer III (Parker). Across recordings, we kept the puffer pipette at a similar distance from some of the recorded cells (∼15 – 30 μm from the soma). The baseline was recorded for 60 s, and the picospritzer was activated for 2-3 s (10 psi), followed by a 120 s washout. For control experiments, we filled the puffer pipette with aCSF, which served as the vehicle. The location of the pipette and duration of the puff were identical to those for serotonin. To analyze the effect of puffing serotonin on NPY neurons, we compared the mean V_rest_ during the baseline period (60 s) with the mean V_rest_ after puff application (60 s after puff onset). Before calculating the mean V_rest_, the data were first median-filtered using a 4000-sample (80 ms) smoothing window to remove action potentials. Action potentials were counted using a custom threshold-crossing algorithm in Igor Pro 9 software (Sutter Instruments). To determine the magnitude of the inward current elicited by serotonin when the puff application was performed in voltage clamp, the data were median-filtered as described above to remove the influence of postsynaptic currents.

To determine if serotonin (30 or 300 μM) has a direct effect on NPY neurons that is independent of GABA_A_, NMDA and AMPA receptors, a subset of recordings (n = 22) was performed in the presence of NBQX (10 μM; selective AMPA receptor antagonist; #HB0442), D-AP5 (50 μM; selective NMDA receptor antagonist; #HB0225), and gabazine (5 μM; selective GABA_A_ receptor antagonist; #HB0442). Antagonists were bath-applied for at least 10 min before the recordings. All drugs were obtained from Hello Bio.

To determine which serotonin receptor mediates the depolarizing effect of serotonin on NPY neurons, we used selective serotonin receptor antagonists: 5-HT2_A_ (20 μM; Ketanserin tartrate; #0908)^35^, 5-HT2_C_ (10 μM; SB-242084; #2901)^36^, and 5-HT7 (5 μM; SB-269970; #1612)^37^. Selective antagonists were bath-applied for at least 10 min after a serotonin-evoked response. All drugs were obtained from TOCRIS.

### Effects of serotonin on postsynaptic currents

To record miniature excitatory postsynaptic currents (mEPSCs), we held the cell at -71 mV, and to record mIPSCs, we held it at -40 mV. Baseline was recorded for 120 s followed by bath application of serotonin (20 μM)^38^. mEPSCs and mIPSCs were recorded in the presence of serotonin after 10 min of bath application. TTX (1 μM) was included in these recordings to abolish spike-driven release of GABA and glutamate. The data were filtered using a 3 kHz low-pass filter before analysis. mEPSCs and mIPSCs were analyzed post hoc using a deconvolution algorithm (Sutter Instrument)^39^. The frequency, amplitude, and inter-event interval (IEI) were quantified before and after serotonin.

### Statistical analysis

Statistical analyses were performed in R (version 4.1.0; https://www.r-project.org) and MATLAB (version R2026a; MathWorks). Graphs were created in either GraphPad Prism (version 11.0.2) or Igor Pro 9. For the comparison between the distribution of *Npy* neurons expressing a serotonin receptor in the ICc *vs* ICx, we used *Welch’s t*-test. For *in situ* hybridization, n values indicate the number of brain slices used for statistical tests, with each brain slice counting as a single sample. Boxplots represent the median, 25^th^ and 75^th^ percentiles (box), and minimum and maximum values (whiskers).

To determine which serotonin receptor influences the membrane potential of NPY neurons, we performed a linear mixed model (LMM) analysis. For this, the “lme4” and “lmerTest” packages were used in R. For electrophysiology paired analysis, we used the Wilcoxon signed-rank test, and data were considered statistically significant when *p* < 0.05. Data are shown as mean ± SD.

Principal component analysis (PCA) was performed in MATLAB using the “coeff” function. The first component of the PCA explained 87.5% of the data. To probe whether responsive vs non-responsive neurons fall into different clusters, the k-means test was performed after PCA using the “kmeans” function in MATLAB. To find the optimal value of k (clusters), we used the elbow method. The statistical test used for each experiment is described in the results.

## Results

### Serotonin depolarizes the membrane potential and increases the firing rate of NPY neurons

Our previous study showed that GABAergic neurons in the IC primarily express the excitatory serotonin receptors^20^. However, it is unknown whether NPY neurons are part of the GABAergic population that expresses serotonin receptors and are therefore modulated by serotonin. To test the effect of serotonin on NPY neurons, we performed whole-cell patch-clamp recordings in brain slices, targeted recordings to NPY neurons identified in the NPY-hrGFP mouse, and used a puff pipette to apply serotonin.

Our results show that, at two concentrations, serotonin depolarizes the membrane potential of NPY neurons and increases firing rate (**Fig. 1).** Application of serotonin (30 μM) depolarized the membrane potential of NPY neurons compared to vehicle (Δ mV: 1.59 ± 1.23 mV vs -0.27 ± 0.56 mV, Wilcoxon signed-rank test, p= 0.003, **Fig. 1A-C**). In these experiments, we always started with the serotonin puff followed by the vehicle. The change in membrane potential (Δ mV) was calculated as the mean membrane potential during the 60 s after serotonin application minus the mean baseline membrane potential over the preceding 60 s. Although the total number of spikes did not differ significantly between serotonin and vehicle, the serotonin puff produced a greater increase in action potential frequency from baseline than vehicle (Number of spikes: 61.00 ± 54.42 vs 17.56 ± 20.98 action potentials, Wilcoxon signed-rank test, p = 0.07. **Fig. 1D**. Δ spike frequency: 0.73 ± 0.61 Hz vs. -0.11 ± 0.17 Hz, Wilcoxon signed-rank test, p = 0.003. **Fig. 1E**).

**Figure 1.**
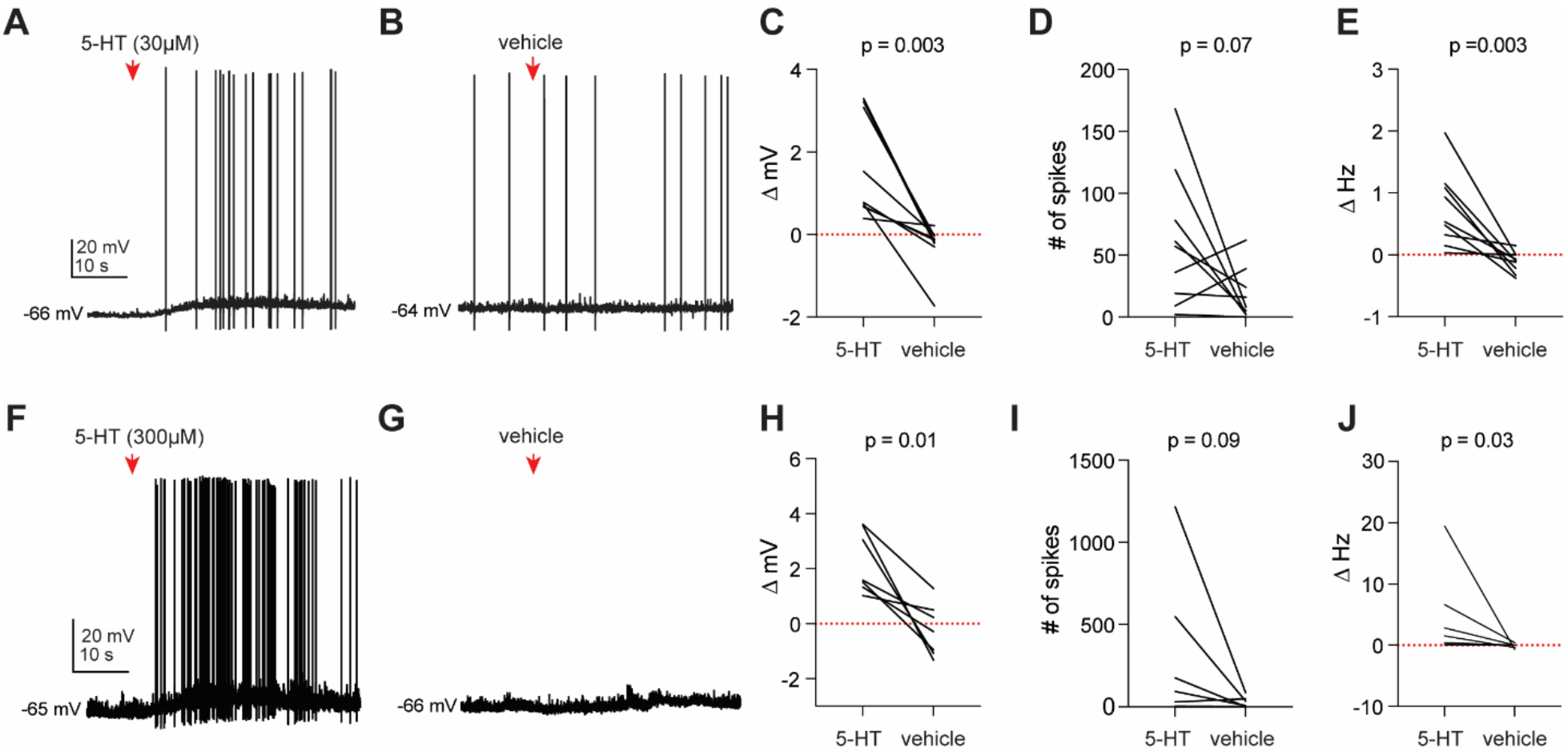
Puff application of serotonin depolarizes IC NPY neurons. (**A**) Serotonin puff (30 μM, red arrow) elicited long-lasting depolarization and spiking in a representative NPY neuron identified in the NPY-hrGFP mouse. (**B**) No effect was observed with the vehicle solution. Compared with vehicle, serotonin increased depolarization of the (**C**) Δ membrane potential, (**D**) the number of spikes, and (**E**) the Δ firing rate. (**F**) Serotonin puff (300μM, red arrow) elicited a long-lasting depolarization and spiking in a representative NPY neuron. (**G**) No effect was observed with the vehicle solution. Compared with vehicle, serotonin increased depolarization of the (**H**) membrane potential, (**I**) the number of spikes, and (**J**) the firing rate. P values from the Wilcoxon signed-rank test are shown atop each plot.

A previous study used a 300 μM concentration of serotonin and found that serotonin modulates spike probability in the auditory brainstem^34^. Using this concentration (**Fig. 1F-J**), we found that puff application of serotonin depolarizes the membrane potential of NPY neurons (Δ mV: 2.24 ± 1.12 mV vs. -0.23 ± 0.95 mV, Wilcoxon signed-rank test, p = 0.01. **Fig. 1H**). Serotonin did not significantly affect the total number of evoked spikes but significantly increased delta spike frequency (Number of spikes: 295 ± 449.10 vs 25 ± 32.56 action potentials, Wilcoxon signed-rank test, p = 0.09. **Fig. 1I**. Δ spike frequency: 4.40 ± 7.00 Hz vs. -0.10 ± 0.35 Hz, Wilcoxon signed-rank test, p = 0.03. **Fig. 1J**).

To analyze currents generated by serotonin receptor activation in NPY neurons, we performed whole-cell voltage-clamp recordings at a holding potential of -71 mV. We found that application of serotonin elicits an inward current in NPY neurons (**Fig. 2A**, raw data on the top and median-filtered data on the bottom). The average current elicited by serotonin was 104.60 ± 43.48 pA. We compared the current evoked by serotonin during 60 s with the same baseline period. We found that serotonin significantly evokes a depolarizing current on NPY neurons (Average holding current, baseline *vs.* 5-HT: 79.88 ± 32.64 pA *vs.* 104.60 ± 43.48 pA, Wilcoxon signed-rank test, p = 0.007. **Fig. 2B**). Furthermore, application of serotonin resulted in an increase in the area under the median-filtered curve (Average area, baseline *vs.* 5-HT4.79*10^6^ ± 1.95*10^6^ pC *vs.* 6.27*10^6^ ± 2.60*10^6^ pC, Wilcoxon signed-rank test, p = 0.007. **Fig. 2C**). Across all cells recorded (n= 74), we only observed hyperpolarization in 1 cell (Δ mV = -1.76 mV, data not shown).

**Fig 2.**
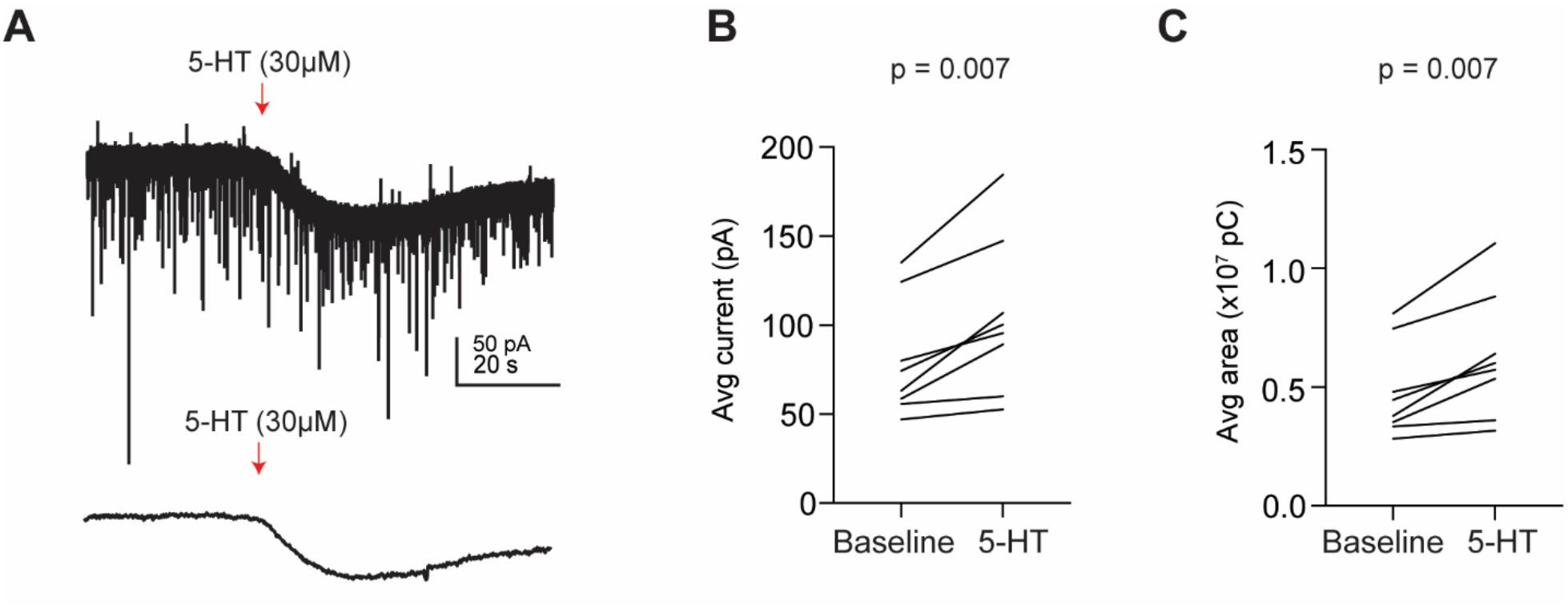
Puff application of serotonin elicits an inward current in NPY neurons. (**A**, top) Raw data showing that puff application of serotonin (30μM, red arrow) elicits an inward current in an NPY neuron identified in the NPY-hrGFP mouse. (**A**, bottom) Median-filtered curve showing the inward current elicited by serotonin. (**B**) Puff application of serotonin increased the average holding current and (**C**) the total charge flux. P values from the Wilcoxon signed-rank test are shown atop each plot.

### The effect of serotonin on NPY neurons does not require activation of presynaptic serotonin receptors

Many GABAergic and glutamatergic neurons in the IC express serotonin receptors^20^. In addition, serotonin also modulates the excitability of classes of neurons that project to the IC, such as cortical pyramidal cells and fusiform cells in the dorsal cochlear nucleus^40–42^. Because serotonin receptors are often located at synaptic terminals, their activation can directly trigger neurotransmitter release. Therefore, serotonin-induced depolarization of NPY neurons may have resulted from terminals converging onto the recorded NPY neuron. To begin to determine whether serotonin directly affects NPY neurons, we pharmacologically blocked GABA_A_, NMDA and AMPA receptors, which mediate a large proportion of fast synaptic transmission, by bath-applying a cocktail of the AMPA receptor antagonist (NBQX ,10 μM), NMDA receptor antagonist (D-AP5, 50 μM), and GABA_A_ receptor antagonist (gabazine, 5 μM). The cocktail of synaptic antagonists was applied after a depolarization induced by serotonin was observed.

We found that in the presence of synaptic antagonists, application of serotonin (30 μM) depolarized the membrane potential of NPY neurons to a similar magnitude as control (Δ mV: 3.40 ± 0.83 mV vs. 3.00 ± 0.14 mV, Wilcoxon signed-rank test, p = 0.44. **Fig. 3A-C**). The overall number of spikes induced by serotonin and the change in spike frequency were not statistically different between control and synaptic blockers (Number of spikes: 343.60 ± 256.04 vs 351.00 ± 343.65 action potentials, Wilcoxon signed-rank test, p > 0.99. **Fig. 3D**. Δ spike frequency: 4.94 ± 4.74 Hz vs 5.03 ± 6.06 Hz, Wilcoxon signed-rank test, p > 0.99. **Fig. 3E**).

**Figure 3.**
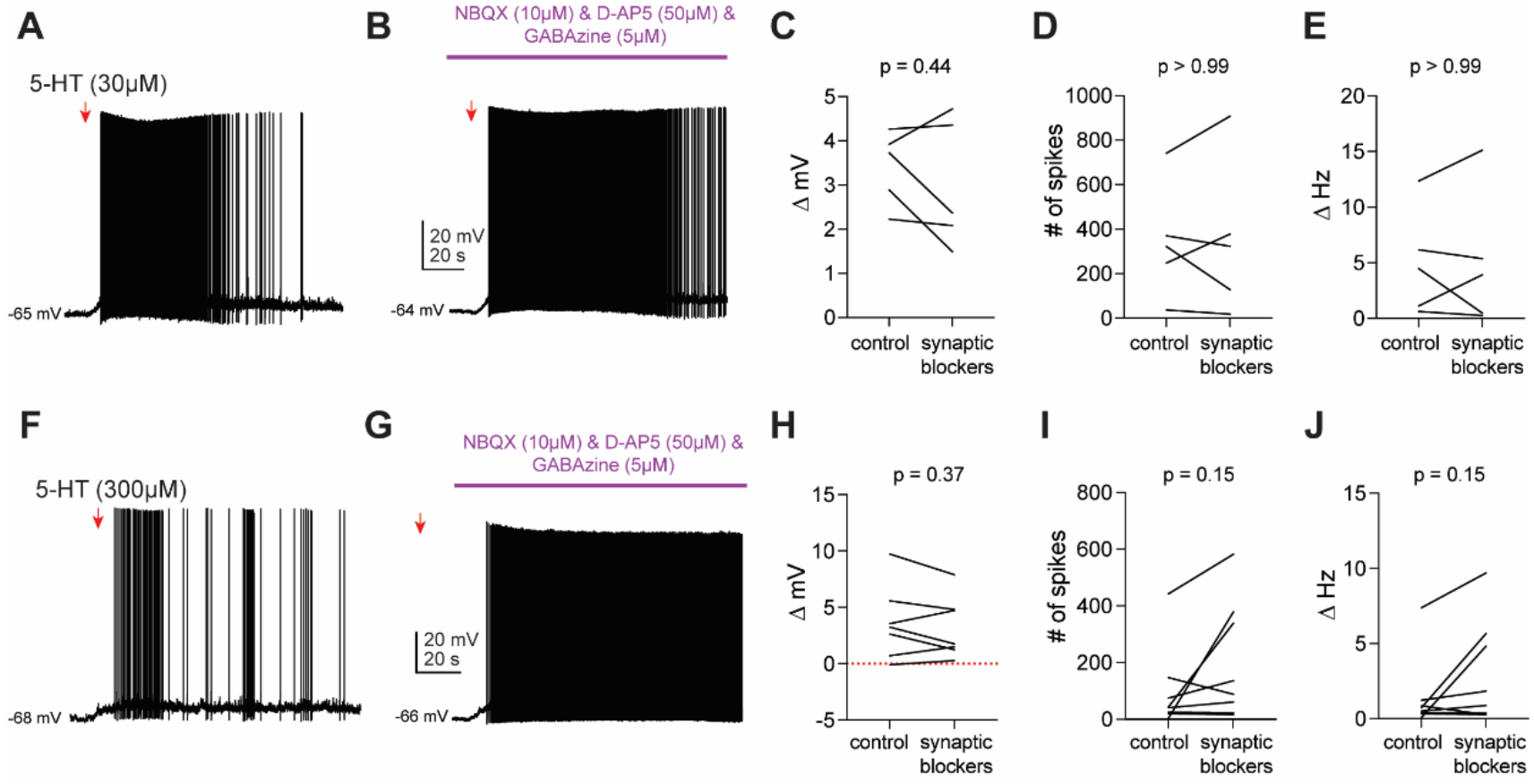
Depolarization of NPY neurons by serotonin is not influenced by presynaptic inputs. (**A**) Serotonin puff (30μM, red arrow) elicited a long-lasting depolarization and spiking in a representative NPY neuron identified in the NPY-hrGFP mouse. (**B**) Further application of fast synaptic transmission blockers did not influence the effect of serotonin. Comparison between control and synaptic blockers shows no difference in the (**C**) magnitude of depolarization of the membrane potential, (**D**) the number of spikes and (**E**) the Δ in firing rate. (**F**) Serotonin puff (300μM, red arrow) elicited a long-lasting depolarization and spiking in a representative NPY neuron. (**G**) The effect of serotonin persisted in the presence of synaptic blockers. (**H**) Comparison between control and synaptic blockers shows no difference in the magnitude of depolarization of the membrane potential, (**I**) the number of spikes, and (**J**) the Δ firing rate. P values from the Wilcoxon signed-rank test are shown atop each plot.

In another group of cells, we repeated the same experiment, but applied serotonin at 300 μM. When comparing the effects of serotonin before and after the application of synaptic blockers, we did not find any statistical difference in changes in membrane potential (Δ mV: 3.62 ± 3.27 mV vs. 3.16 ± 2.72 mV, Wilcoxon signed-rank test, p = 0.37. **Fig 3F-H**), number of spikes evoked by serotonin (Number of spikes: 100.00 ±145.50 vs. 203.00 ± 206.50 action potentials, Wilcoxon signed-rank test, p = 0.15. **Fig. 3I**) and changes in spike frequency (Δ spike frequency:1.43 ± 2.42 Hz vs. 2.97 ± 3.44 Hz, Wilcoxon signed-rank test p = 0.15. **Fig. 3J**). Together, these data suggest that serotonin strongly depolarized NPY neurons and this effect does not require the activation of presynaptic serotonin receptors.

### Npy neurons primarily express Htr2a and Htr2c

Serotonin modulates neuronal excitability by binding to a large and diverse family of serotonin receptors^7^. The majority of serotonin receptors are G-protein-coupled receptors (5-HT1, 5-HT2, 5-HT4, 5-HT5, 5-HT6, and 5-HT7), with exception of the ionotropic receptor 5-HT3 receptor^7,43–45^. Previous studies used in vivo electrophysiology and found that different types of serotonin receptors modulate the activity of neurons in the IC^15,30,46^. In our recent study, we found that IC GABAergic neurons mainly express the serotonin receptors *Htr2a*, *Htr2c* and *Htr7* which typically produce an excitatory respinse^20^. Because serotonin depolarizes NPY neurons and increases their firing frequency, we hypothesized that NPY neurons express excitatory serotonin receptors. To test this hypothesis, we performed in situ hybridization using probes to label *Npy*, *Htr2a, Htr2c, Htr7,* and *Htr3a.* Our *in situ* hybridization shows that ∼44% of IC *Npy* neurons express *Htr2a,* ∼60% express *Htr2c,* and ∼29% co-express both receptors (**Figure 4A-H**, **Table 1**).

**Figure 4.**
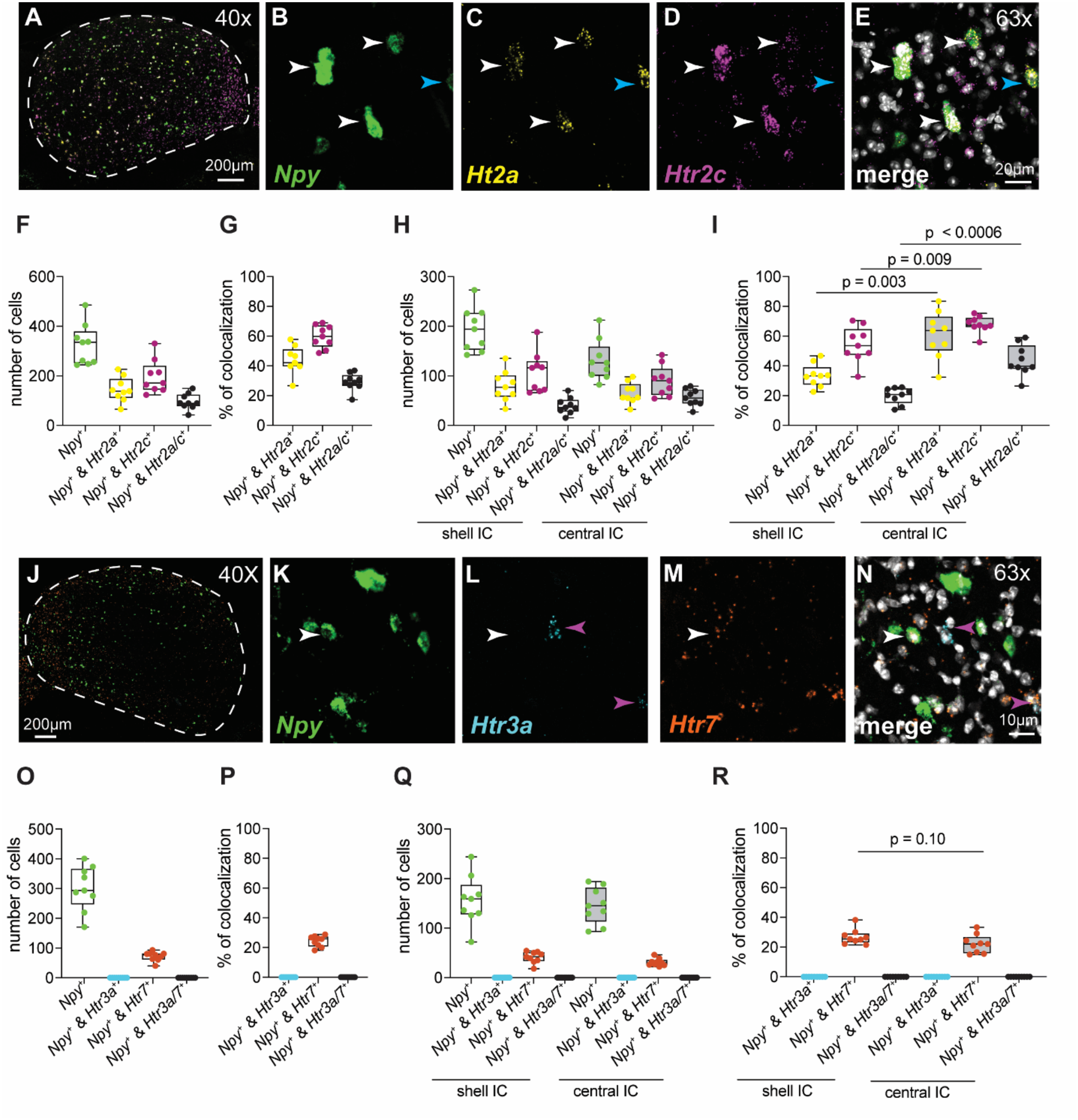
The majority of NPY neurons primarily express Htr2a and/or Htr2c mRNA. Nearly 25% of NPY neurons express Htr7 mRNA. Fluorescent in situ hybridization was used to determine the expression patterns of Npy, Htr2a, Htr2c, Htr3a, and Htr7 in the C57BL/6J mice. (**A**) Coronal IC section showing the distribution of Npy (green), Htr2a (yellow), and Htr2c (magenta) in the IC. High-magnification confocal images show that (**B**) Npy neurons colabel with (**C**) Htr2a and (**D**) Htr2c. (**E**) Merge of all channels. DAPI is shown in white. White arrows indicate Npy neurons that express both Hr2a and Htr2c. Blue arrows indicate Npy neurons expressing only Htr2a. (**F**) Boxplot showing the number of Npy+ neurons, Npy neurons that express Htr2a, Htr2c or a combination of both receptors in the whole IC. (**G**) Boxplot showing the percentage of colocalization between Npy and Htr2a, Npy and Htr2c, Npy and Htr2a/c in the whole IC. (**H**) Boxplot showing the number of Npy+ neurons, Npy neurons that express Htr2a, Htr2c or a combination of both receptors in the central and shell IC. (**I**) Boxplot showing the percentage of colocalization between Npy and Htr2a, Npy and Htr2c, Npy and Htr2a/c in the central and shell IC. The p values from Welch’s t tests are shown atop each plot, comparing the percentage of Npy neurons expressing the serotonin receptors in the central nucleus vs. shell IC. In all cases, each dot represents a single brain slice, treated as a single sample. (**J**) Coronal IC section showing the distribution of Npy (green), Htr3a (cyan), and Htr7 (orange) in the IC. High-magnification confocal images show that (**K**) Npy neurons (white arrows) do not colabel with (**L,** magenta arrows) Htr3a but overlap with (**M**) Htr7. (**N**) Merge of all channels. DAPI is shown in white. (**O**) Boxplot showing the number of Npy+ neurons, Npy neurons that express Htr3a, Htr7 or a combination of both receptors in the whole IC. (**P**) Boxplot showing the percentage of colocalization between Npy and Htr3a, Npy and Htr7, Npy, Htr3a and Htr7 in the whole IC. (**Q**) Boxplot showing the number of Npy+ neurons, Npy neurons that express Htr3a, Htr7 or a combination of both receptors in the central and shell IC. (**R**) Boxplot showing the percentage of colocalization between Npy and Htr3a, Npy and Htr7, Npy, Htr3a and Htr7 in the central and shell IC. The α values from Welch’s t tests are shown atop each plot, comparing the percentage of Npy neurons expressing Htr7 in the central nucleus vs. shell IC. In all cases, each dot represents a single brain slice, treated as a single sample.

**Table 1.** Npy neurons express Htr2a and Htr2c.

| **Mouse** | **Slice** | ***Npy*** | ***Npy* & *Htr2a*** | **% of co-label** | ***Npy* & *Htr2c*** | **% of co-label** | ***Npy* & *Htr2a/c*** | **% of co-label** |
|---|---|---|---|---|---|---|---|---|
| Female #1 | Caudal | 337 | 142 | 42.1 | 164 | 48.7 | 89 | 26.4 |
|  | Medial | 353 | 204 | 57.8 | 211 | 59.8 | 130 | 36.8 |
|  | Rostral | 248 | 119 | 47.9 | 171 | 68.9 | 89 | 35.9 |
| Female #2 | Caudal | 261 | 104 | 39.8 | 147 | 56.3 | 75 | 28.7 |
|  | Medial | 335 | 133 | 39.7 | 214 | 63.9 | 90 | 26.9 |
|  | Rostral | 403 | 169 | 41.9 | 266 | 66.0 | 116 | 28.8 |
| Male #1 | Caudal | 256 | 138 | 53.9 | 143 | 55.9 | 80 | 31.2 |
|  | Medial | 485 | 226 | 46.6 | 330 | 68.0 | 149 | 30.7 |
|  | Rostral | 244 | 65 | 26.6 | 123 | 50.4 | 42 | 17.2 |
| **Total** |  | **2922** | **1300** | **44.0** | **1769** | **59.8** | **860** | **29.2** |

Next, we want to determine whether *Npy* neurons expressing serotonin receptors are differentially distributed across the two subdivisions of the IC: the central nucleus (ICc), which encodes most of the auditory information, and the shell of the IC, which integrates somatosensory information (dorsal cortex and lateral cortex are here combined as ICx). Our data show that the percentage of *Npy* neurons expressing either *Htr2a, Htr2c* or a combination of both receptors was higher in the central IC than in the shell IC (*Npy* & *Htr2a,* ICc: 60.7 ± 15.6 % vs. ICx: 33.5 ± 7.7 %, Welch’s *t-test,* p = 0.003; *Npy* & *Htr2c,* ICc: 67.9 ± 5.6 % vs. ICx: 54.4 ± 11.9 %, Welch’s *t-test,* p = 0.009; *Npy* & *Htr2a/c,* ICc: 43.7 ± 10.3 % vs. ICx: 20 ± 5.5 %, Welch’s *t-test,* p < 0.0006; **Fig. 4I**, **Tables 2** and **3**).

**Table 2.**
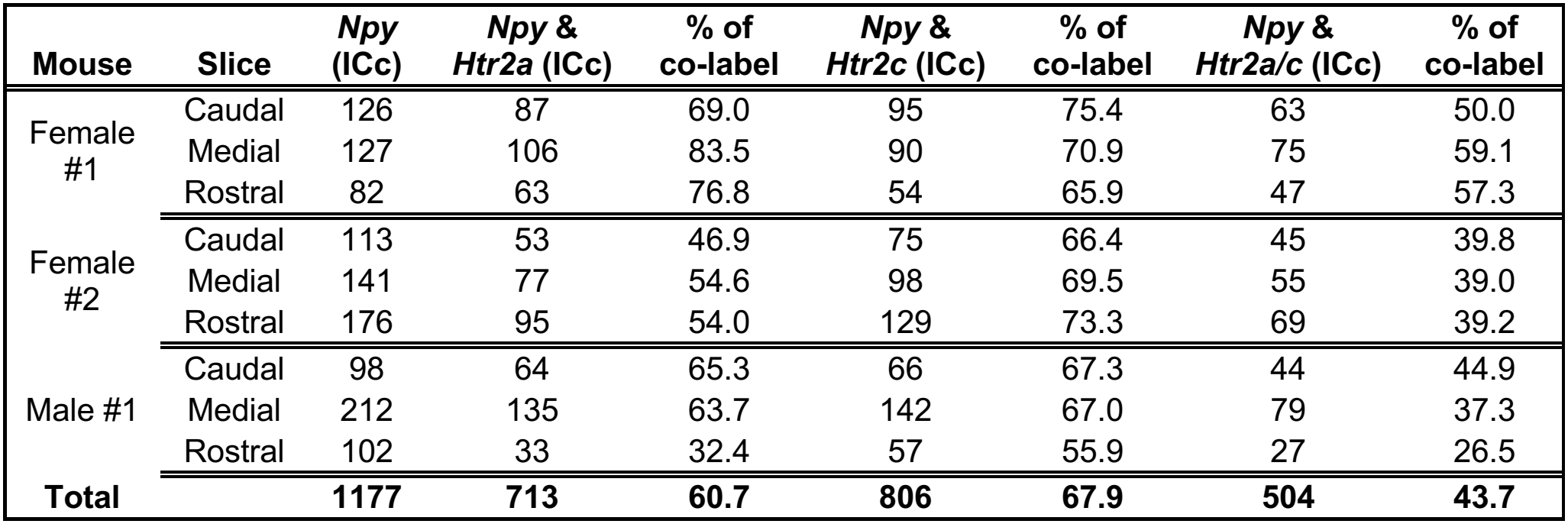
Over 60% of Npy neurons in the central nucleus express Htr2a or Htr2c.

| **Mouse** | **Slice** | ***Npy* (ICc)** | ***Npy* & *Htr2a* (ICc)** | **% of co-label** | ***Npy* & *Htr2c* (ICc)** | **% of co-label** | ***Npy* & *Htr2a/c* (ICc)** | **% of co-label** |
|---|---|---|---|---|---|---|---|---|
| Female #1 | Caudal | 126 | 87 | 69.0 | 95 | 75.4 | 63 | 50.0 |
|  | Medial | 127 | 106 | 83.5 | 90 | 70.9 | 75 | 59.1 |
|  | Rostral | 82 | 63 | 76.8 | 54 | 65.9 | 47 | 57.3 |
| Female #2 | Caudal | 113 | 53 | 46.9 | 75 | 66.4 | 45 | 39.8 |
|  | Medial | 141 | 77 | 54.6 | 98 | 69.5 | 55 | 39.0 |
|  | Rostral | 176 | 95 | 54.0 | 129 | 73.3 | 69 | 39.2 |
| Male #1 | Caudal | 98 | 64 | 65.3 | 66 | 67.3 | 44 | 44.9 |
|  | Medial | 212 | 135 | 63.7 | 142 | 67.0 | 79 | 37.3 |
|  | Rostral | 102 | 33 | 32.4 | 57 | 55.9 | 27 | 26.5 |
| **Total** |  | **1177** | **713** | **60.7** | **806** | **67.9** | **504** | **43.7** |

**Table 3.** Over 50% of Npy neurons in the shell IC express Htr2c.

| **Mouse** | **Slice** | ***Npy* (ICx)** | ***Npy* & *Htr2a* *(ICx)*** | **% of co-label** | ***Npy* & *Htr2c* *(ICx)*** | **% of co-label** | ***Npy* & *Htr2a/c* *(ICx)*** | **% of co-label** |
|---|---|---|---|---|---|---|---|---|
| Female #1 | Caudal | 211 | 55 | 26.1 | 69 | 32.7 | 26 | 12.3 |
|  | Medial | 226 | 98 | 43.4 | 121 | 53.5 | 55 | 24.3 |
|  | Rostral | 166 | 56 | 33.7 | 117 | 70.5 | 42 | 25.3 |
| Female #2 | Caudal | 148 | 51 | 34.5 | 72 | 48.6 | 30 | 20.3 |
|  | Medial | 194 | 56 | 28.9 | 116 | 59.8 | 35 | 18.0 |
|  | Rostral | 227 | 74 | 32.6 | 137 | 60.4 | 47 | 20.7 |
| Male #1 | Caudal | 158 | 74 | 46.8 | 77 | 48.7 | 36 | 22.8 |
|  | Medial | 273 | 91 | 33.3 | 188 | 68.9 | 70 | 25.6 |
|  | Rostral | 142 | 32 | 22.5 | 66 | 46.5 | 15 | 10.6 |
| **Total** |  | **1745** | **587** | **33.5** | **963** | **54.4** | **356** | **20.0** |

We previously showed that IC GABAergic neurons can also express *Htr7*^20^. In addition, previous studies used a 5-HT3 receptor-selective agonist to record IC neuron responses in vitro and in vivo using electrophysiology. These studies found that 5-HT3 activation depolarizes IC neurons and can either facilitate or suppress auditory responses^30,31^. To determine whether *Npy* neurons also express these receptors, an *in situ* hybridization assay was performed using probes to label *Npy*, *Htr3a*, and *Htr7* (**Fig. 4J-N**, **Table 4**). Our data showed that ∼25% *Npy* neurons colocalize with *Htr7* (**Fig. 4R**), and no statistically significant difference was observed when comparing the distribution of *Npy* neurons expressing *Htr7* in the central and shell IC (ICx: 26.8 ± 5.0 % vs. ICc: 22.1 ± 6.2 %, Welch’s *t-test,* p = 0.10; **Fig. 4R**). We did not see any colocalization between *Npy* and *Htr3a.* We counted every cell expressing DAPI in our slices that expresses the *Htr3a* receptor, and we saw nearly no expression of *Htr3a* in the IC (**Fig. 4L**, **Table 5**). All functional 5-HT3 receptors require at least one A subunit ^47,48^. Thus, this receptor is likely not expressed by cell bodies in the IC. Since this contradicts previous studies^30,31^, we also included hippocampal slices in our assay in which the expression of *Htr3a* has been well validated ^49,50^. Consistent with other studies, we observe high *Htr3a* expression in the hippocampus. Therefore, the lack of expression in the IC is not due to any limitation in our assay (**Fig. 5**).

**Figure 5.**
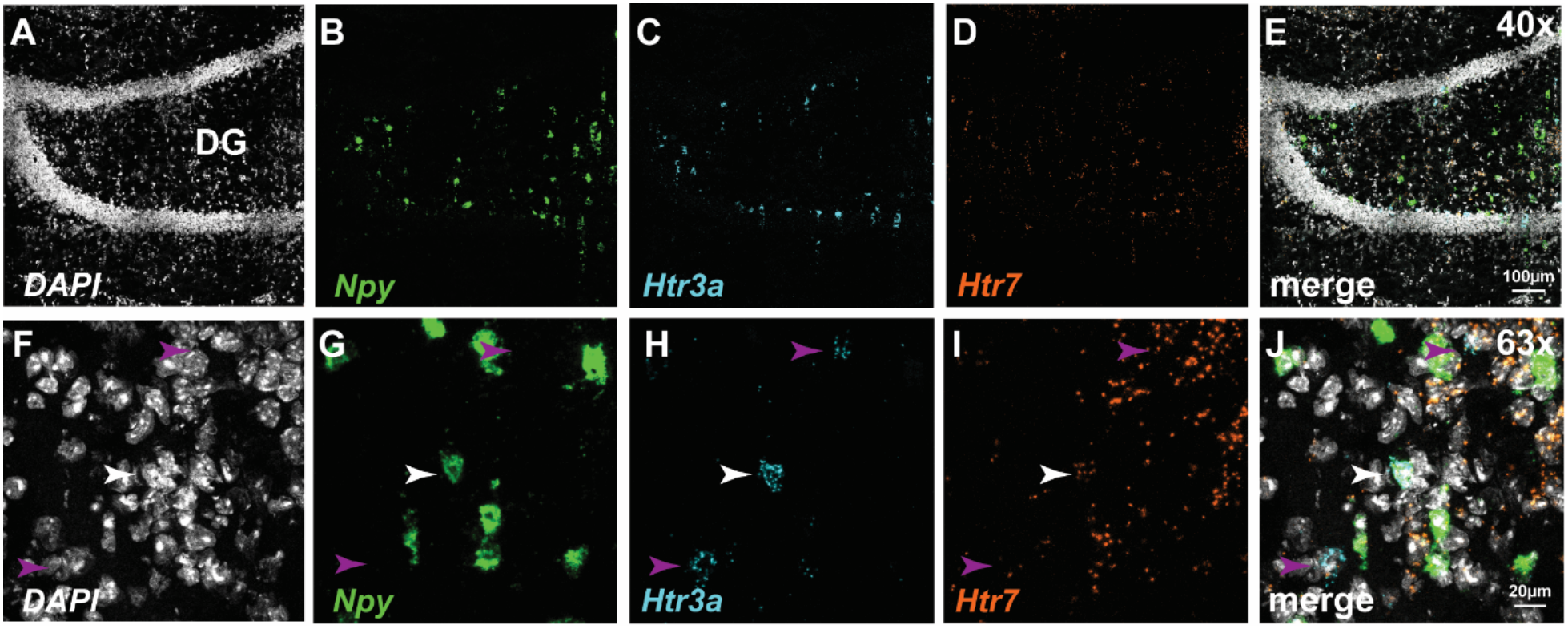
Htr7 and Htr3 mRNA are expressed in the hippocampus. (**A**) Coronal hippocampal section from a C57BL/6J mouse showing the expression of (**A**) DAPI, (**B**) Npy, (**C**) Htr3a, (**D**) Htr7 and (**E**) a merge of all channels. (**F-J**) Higher magnification confocal images. White arrows indicate neurons co-expressing Npy, Htr3a and Htr7.

**Table 4.** Nearly 25% of Npy neurons express Htr7.

| **Mouse** | **Slice** | ***Npy*+** | ***Npy*+ *&* *Htr7*+** | **% of co-label** | ***Npy*+ (ICx)** | ***Npy*+ & *Htr7*+ (ICx)** | **% of co-label** | ***Npy*+ (ICc)** | ***Npy*+ & *Htr7*+ (ICc)** | **% of co-label** |
|---|---|---|---|---|---|---|---|---|---|---|
| Female #1 | Caudal | 293 | 81 | 27.6 | 159 | 42 | 26.4 | 134 | 39 | 29.1 |
|  | Medial | 373 | 81 | 21.7 | 244 | 54 | 22.1 | 129 | 27 | 20.9 |
|  | Rostral | 219 | 63 | 28.8 | 126 | 32 | 25.4 | 93 | 31 | 33.3 |
| Male #1 | Caudal | 287 | 77 | 26.8 | 136 | 52 | 38.2 | 151 | 25 | 16.6 |
|  | Medial | 400 | 80 | 20.0 | 206 | 50 | 24.3 | 194 | 30 | 15.5 |
|  | Rostral | 357 | 93 | 26.1 | 168 | 47 | 28.0 | 189 | 46 | 24.3 |
| Male #2 | Caudal | 170 | 40 | 23.5 | 72 | 18 | 25.0 | 98 | 22 | 22.4 |
|  | Medial | 337 | 61 | 18.1 | 163 | 35 | 21.5 | 174 | 26 | 14.9 |
|  | Rostral | 275 | 71 | 25.8 | 130 | 39 | 30.0 | 145 | 32 | 22.1 |
| **Total** |  | **2711** | **647** | **24.3** | **1404** | **369** | **26.8** | **1307** | **278** | **22.1** |

**Table 5.** Htr3a is rarely expressed in the IC.

| **Mouse** | **Slice** | **Total** | ***Htr3a*+ (ICx)** | ***Htr3a*+ (ICc)** |
|---|---|---|---|---|
| Female #1 | Caudal | 34 | 18 | 16 |
|  | Medial | 28 | 18 | 10 |
|  | Rostral | 16 | 3 | 13 |
| Male #2 | Caudal | 44 | 14 | 30 |
|  | Medial | 26 | 15 | 11 |
|  | Rostral | 17 | 10 | 7 |
| Male #1 | Caudal | 16 | 6 | 10 |
|  | Medial | 17 | 9 | 8 |
|  | Rostral | 13 | 3 | 10 |
| **Total** |  | **211** | **96** | **115** |

### Serotonin modulates NPY neurons by activation of 5-HT2_A_ and 5-HT2_C_ receptors

Our in situ hybridization suggests that NPY neurons express *Htr2a*, *Htr2c,* and/or *Htr7*. To determine which receptor mediates the depolarization and increased action-potential firing in NPY neurons, we bath-applied selective serotonin receptor antagonists after puff application of serotonin. Puff application of 30 μM serotonin depolarized NPY neurons, evoking action potentials (**Fig. 6A**). Subsequent Bath application of the 5-HT7 selective antagonist (SB-269970, 5 μM) did not significantly alter the effect of serotonin on the membrane potential, overall number of evoked spikes, and changes in firing rate (Δ mV: 2.16 ± 2.63 mV vs. 1.46 ± 2.28 mV, LMM: β = 0.81, p = 0.53. Number of spikes: 331.9 ± 256.8 vs. 397 ± 330.2 action potentials, LMM: β = -23.55, p = 0.98. Δ spike frequency: 4.81 ± 4.08 Hz vs. 5.66 ± 5.66 Hz, LMM: β = 0.86, p = 0.93. **Fig. 6B, E-G**). Next, we bath-applied a 5-HT2_C_ antagonist (SB-242084, 10 μM) and puff-applied serotonin. In the presence of the 5-HT7 and 5-HT2_C_ selective antagonists, serotonin still depolarized the membrane potential, but the number of evoked spikes was significantly reduced (Δ mV: 2.16 ± 2.63 mV vs. 1.24 ± 1.20 mV, LMM: β = -1.59, p = 0.06. Number of spikes: 331.9 ± 256.8 vs. 92.33 ± 129 action potentials, LMM: β = -225.56, p = 0.02. Δ spike frequency: 4.81 ± 4.08 Hz vs. 0.91 ± 1.36 Hz, LMM: β = -3.88, p = 0.06. **Fig. 6C, E-G**). Finally, application of the 5-HT2_A_ selective antagonist (ketanserin tartrate, 20 μM) significantly reduced depolarization as well as the number of spikes and firing frequency (Δ mV: 2.16 ± 2.63 mV vs. 0.19 ± 0.77 mV, LMM: β = -2.43, p = 0.003. Number of spikes: 331.9 ± 256.8 vs. 2.75 ± 3.57 action potentials, LMM: β = -335.62, p = 0.0008. Δ spike frequency: 4.81 ± 4.08 Hz vs. -0.02 ± 0.09 Hz, LMM: β = -4.97, p = 0.01. **Fig. 6 D-G**).

**Figure 6.**
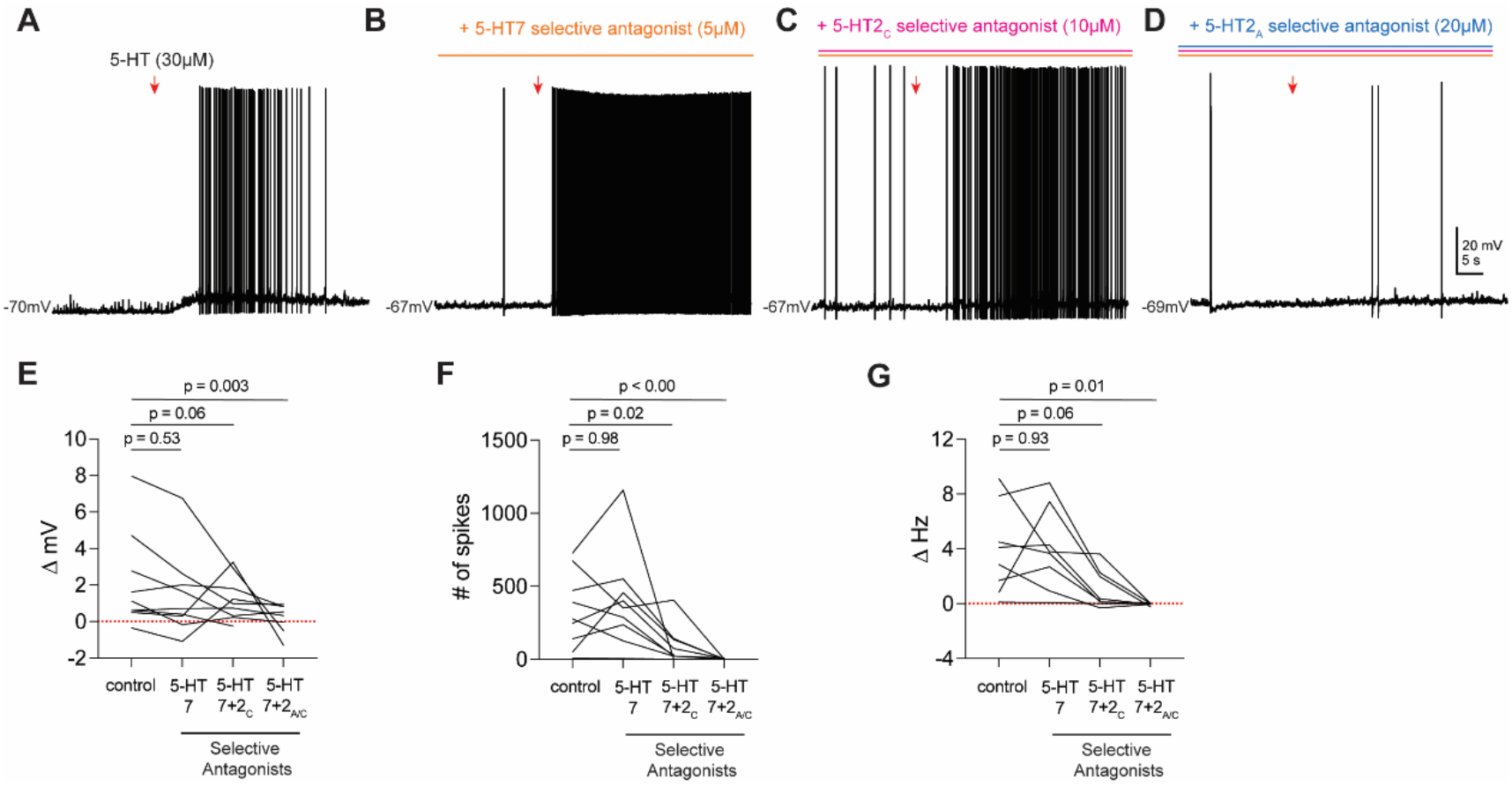
The 5-HT7 receptor does not influence the serotonin-evoked depolarization in NPY neurons. (**A**) Serotonin puff (30 μM, red arrow) elicited long-lasting depolarization and spiking in a representative NPY neuron identified in the NPY-hrGFP mouse. (**B**) Bath application of the 5-HT7 selective antagonist (SB-269970, 5 μM) did not affect the magnitude of the response. (**C**) Bath application of the 5-HT2_C_ selective antagonist (SB-242084, 10 μM) diminished the number of evoked spikes. (**D**) Bath application of the 5-HT2_A_ selective antagonist (Ketanserin tartrate, 20 μM) diminished the Δ membrane potential, number of evoked spikes, and firing frequency. (**E**) Graph showing the changes in Δ membrane potential obtained by subtracting the average membrane potential during 60 s of control from the average 60 s after serotonin application. (**F**) Graph showing the changes in the number of spikes. (**G**) Graph showing the changes in the Δ firing rate obtained by subtracting firing frequency during 60 s of control from the firing frequency during 60 s after serotonin application. Red dotted lines represent the zero level. P values were obtained with a linear mixed model and are shown atop each graph.

Our results thus far indicate that the effect of serotonin on NPY neurons is primarily mediated by 5-HT2_A_ and 5-HT2_C_. We used selective antagonists to block these receptors. However, serotonergic pharmacology can have off-target effects because these serotonin receptors share similar structures. Additionally, our in situ hybridization suggests that NPY neurons can express a combination of these receptors. Thus, to test the contribution of 5-HT2_A_ in the serotonin-evoked response on NPY neurons, we shuffled the order of bath application and began the experiment by applying the 5-HT2_A_ selective antagonist followed by the 5-HT2_C_ selective antagonist (**Fig. 7**). Application of serotonin (30 μM) depolarized the membrane potential of NPY neurons and evoked action potentials (**Fig. 7A**). After bath application of the 5-HT2_A_ selective antagonist there was a decrease in the change in the membrane potential compared to the baseline period (Δ mV: control vs. 5-HT2_A_ antagonist: 1.62 ± 0.96 mV vs. 0.24 ± 0.67 mV, LMM: β = -1.38, p = 0.007. **Fig. 7B**, **D**). Further application of the 5-HT2_C_ selective antagonist decreased remaining depolarization in two cells, but the effect was not significantly different from the 5-HT2_A_ antagonist alone. (Δ mV: control vs. 5-HT2_C_ antagonist: 1.62 ± 0.96 mV vs. -0.19 ± 0.41 mV, LMM: β = -1.82, p = 0.001. Δ mV: 5-HT2_A_ antagonist vs. 5-HT2_C_ antagonist: 0.24 ± 0.67 mV vs. -0.19 ± 0.41 mV, LMM: β = -0.44, p = 0.18. **Fig. 7C**, **D**). The overall number of spikes did not significantly decrease after application of both antagonists (Number of spikes: control vs. 5-HT2_A_ antagonist: 176 ± 241 vs. 27.3 ± 24.3 action potentials, LMM: β = -148.6, p = 0.19. Number of spikes: control vs. 5-HT2_C_ antagonist: 176 ± 241 vs. 41.6 ± 106 action potentials, LMM: β = -134.4, p= 0.25. **Fig. 7E**). Although we see a trend towards a decrease in the Δ spike frequency, application of the 5-HT2_A_ and 5-HT2_C_ antagonists did not significantly abolish the response (Δ spike frequency: control vs. 5-HT2_A_ antagonist: 2.21 Hz ± 2.77 Hz vs. 0.11 Hz ± 0.24 Hz, LMM: β = -2.10, p = 0.08. Δ spike frequency: control vs. 5-HT2_C_ antagonist: 2.21 Hz ± 2.77 Hz vs. 0.34 Hz ± 1.11 Hz, LMM: β = -1.77, p= 0.16. **Fig. 7F**).

**Figure 7.**
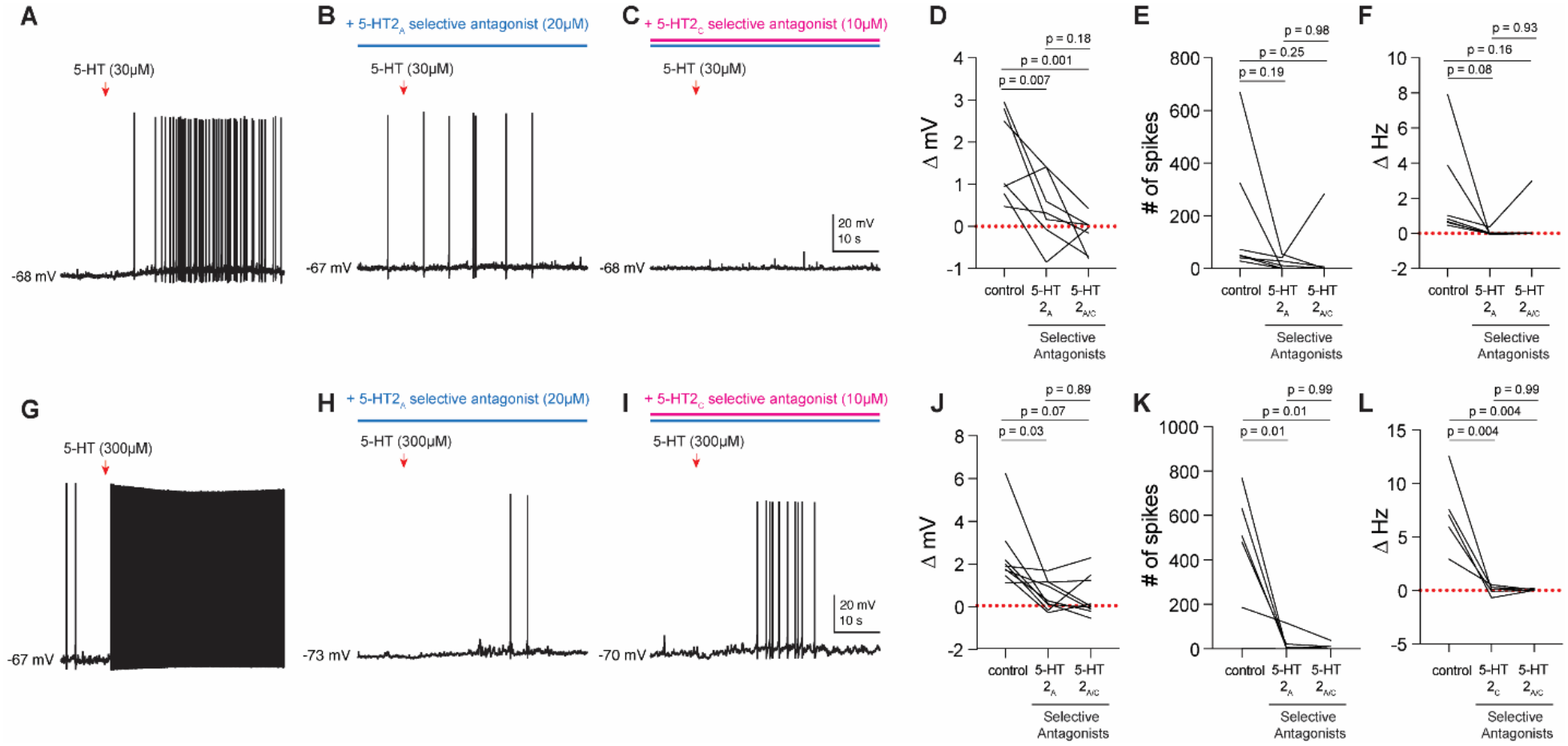
The 5-HT2_A_ and 2_C_ receptors mediate serotonin-evoked excitation in NPY neurons. (**A**) Serotonin puff (30 μM, red arrow) elicited long-lasting depolarization and spiking in a representative NPY neuron identified in the NPY-hrGFP mouse. (**B**) 5-HT2_A_ selective antagonist (Ketanserin tartrate, 20 μM) diminished the delta membrane potential. (**C**) Bath application of the 5-HT2_C_ selective antagonist (SB-242084, 10 μM) showed no statistical difference when compared to the effect of the 5-HT2_A_ selective antagonist alone. (**D**) Graph showing the changes in Δ membrane potential obtained by subtracting the average membrane potential during 60 s of control from the average 60 s after serotonin application. (**E**) Graph showing the changes in the number of spikes. (**F**) Graph showing changes in Δ firing rate, obtained by subtracting the firing frequency during 60 s of control from the firing frequency during 60 s after serotonin application. P values were obtained with a linear mixed model and are shown atop each graph. Red dotted lines represent the zero level. (**G**) Serotonin puff (300 μM, red arrow) elicited long-lasting depolarization and spiking in a representative NPY neuron identified in the NPY-hrGFP mouse. (**H**) 5-HT2_A_ selective antagonist (Ketanserin tartrate, 20 μM) diminished the Δ membrane potential, number of spikes and Δ firing rate. (**I**) Bath application of the 5-HT2_C_ selective antagonist (SB-242084, 10 μM) showed no statistical difference when compared to the effect of the 5-HT2_A_ selective antagonist alone. (**J**) Graph showing the changes in Δ membrane potential obtained by subtracting the average membrane potential during 60 s of control from the average 60 s after serotonin application. (**K**) Graph showing the changes in the number of spikes. (**L**) Graph showing the changes in the Δ firing rate obtained by subtracting firing frequency during 60 s of control from the firing frequency during 60 s after serotonin application. P values were obtained with a linear mixed model and are shown atop each graph. Red dotted lines represent the zero level.

We next tested the effect of these antagonists using serotonin at a concentration of 300 μM. Our data show that application of the 5-HT2_A_ antagonist significantly decreased the depolarization evoked by serotonin (Δ mV: control vs. 5-HT2_A_ antagonist: 1.69 ± 1.71 mV vs. 0.36 ± 0.77 mV, LMM: β = -1.33, p = 0.03. **Fig. 7G, J**). Further application of the 5-HT2_C_ selective antagonist decreased remaining depolarization in one cell, but the effect was not significantly different from the 5-HT2_A_ antagonist alone (Δ mV: 5-HT2_A_ antagonist vs. 5-HT2_C_ antagonist: 0.36 ± 0.77 mV vs. 0.57 ± 0.85 mV, LMM: β = -1.12, p = 0.89. **Fig. 7J**). A similar effect was observed in the spike count and frequency when we analyzed the effect of serotonin in the presence of the 5-HT2_A_ and 5-HT2_C_ antagonists (Number of spikes: control vs. 5-HT2_A_ antagonist: 286.00 ± 311.00 vs. 16.20 ± 38.00 action potentials, LMM: β = -270.00, p = 0.01. Number of spikes: control vs. 5-HT2_C_ antagonist: 286.00 ± 311.00 vs. 6.44 ± 12.60 action potentials, LMM: β = -279.78, p= 0.01. **Fig. 7K**. Δ spike frequency: control vs. 5-HT2_A_ antagonist: 6.00 ± 4.28 Hz vs. -0.03 ± 0.42 Hz, LMM: β = -6.03, p= 0.004. Δ spike frequency: control vs. 5-HT2_C_ antagonist: 6.00 ± 4.28 Hz vs. 0.05 ± 0.07 Hz, LMM: β = -5.95, p= 0.004. **Fig. 7L**). Together, our in situ hybridization and brain slice electrophysiology pharmacology suggest that serotonergic modulation of NPY neurons is largely mediated by 5-HT2_A_ receptors, with a contribution from 5-HT2_c._

### Serotonin reduces the frequency of miniature excitatory inputs to NPY neurons

Next, we want to determine whether serotonin affects the frequency and amplitude of spontaneous excitatory currents to NPY neurons. To do so, we performed whole-cell voltage-clamp recordings targeted at NPY neurons. For these experiments, our bath solution contained tetrodotoxin (TTX, 1 μM) to isolate action-potential-independent events. After a 2-min baseline recording, we bath-applied serotonin (20 μM) and measured changes in mEPSC frequency and amplitude. Our data show that serotonin has heterogeneous effects on mEPSC amplitude and frequency in NPY neurons. (**Fig. 8A-G**). Statistical analysis of the combined data did not show any statistical difference in the median amplitude (control vs 5-HT: 17.48 ± 12.12 pA *vs.* 12.57 ± 2.75 pA, mean ± SD of per-cell median amplitudes, Wilcoxon signed-rank test p = 0.24. **Fig. 8B**). When analyzing the median inter-event interval (IEI) and median frequency, we also observed heterogeneous effects of serotonin. Statistical analysis of the combined data did not show any statistical difference in the median IEI (control *vs*. 5-HT: 0.48 ± 0.5 s *vs.* 0.63 ± 0.39 s, mean ± SD of per-cell median IEI, Wilcoxon signed-rank test p = 0.15. **Fig. 8C**). Finally, serotonin application had heterogeneous effects on the median of the overall frequency (total event count/time) of mEPSC in NPY neurons. The combined data showed that serotonin leads to a decrease in the median overall frequency of mEPSCs to NPY neurons (control vs. 5-HT: 2.15 ± 1.09 Hz vs. 1.42 ± 0.86 Hz, mean ± SD of median overall frequency, Wilcoxon signed-rank test p = 0.04; **Fig. 8D**).

**Fig 8.**
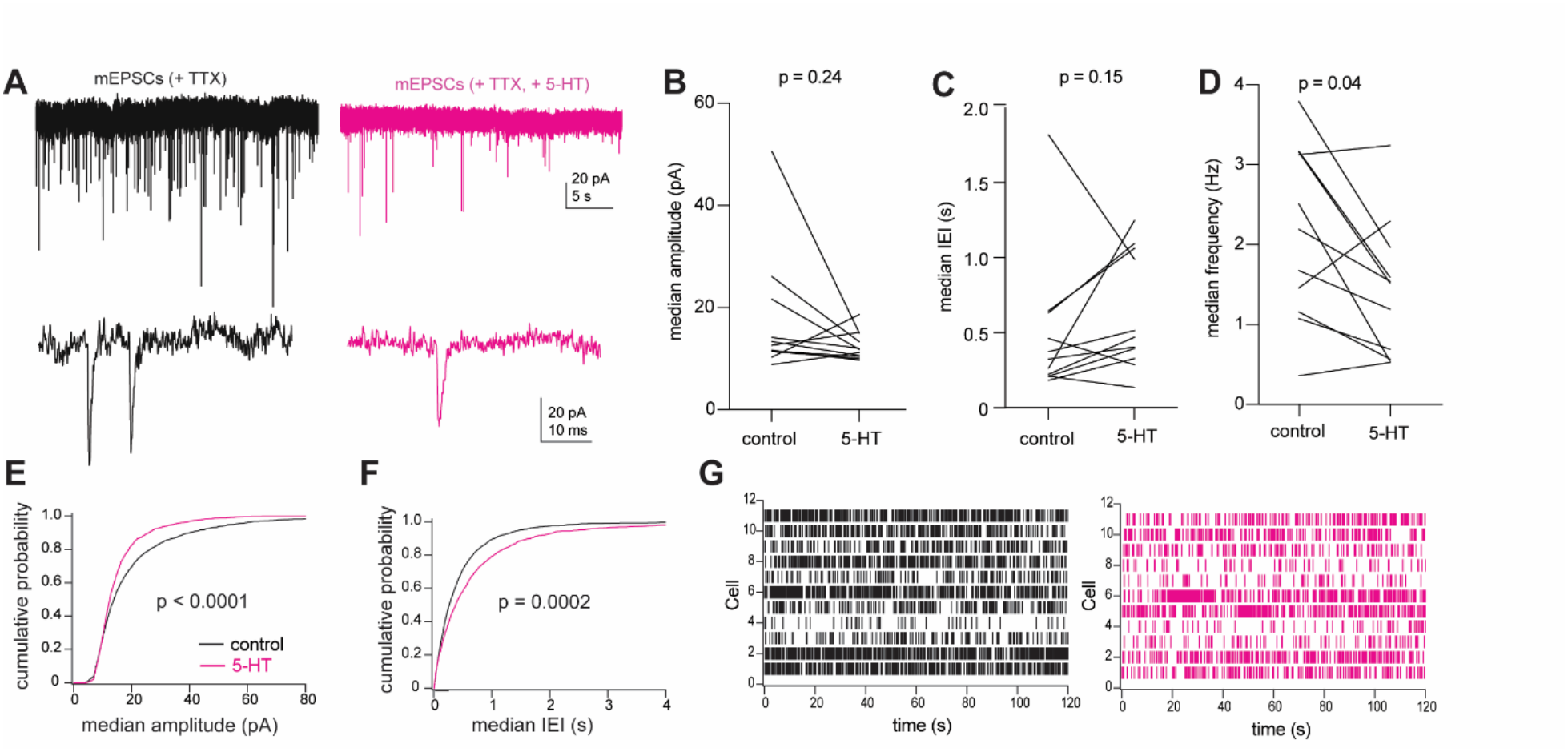
Serotonin reduces the frequency of miniature excitatory inputs to NPY neurons. (**A**) Representative traces of voltage clamp recordings showing miniature excitatory postsynaptic currents (mEPSCs) before (black) and after (magenta) serotonin. (**B**) Graph showing that serotonin did not affect the median amplitude. (**C**) Graph showing that serotonin did not affect the median inter-event interval (IEI). (**D**) Graph showing that serotonin decreased the overall median frequency. The Wilcoxon signed-rank tests are shown atop each plot. (**E**) Cumulative distribution plots suggest that serotonin shifts the cumulative amplitude distribution to smaller values. (**F**) Cumulative distribution plots suggest that serotonin shifts the IEI towards longer intervals. P values from a two-sample Kolmogorov–Smirnov test are shown in the figure. (**G**) Raster plots showing all the events detected across the 120 s of recordings. Control is represented in black and serotonin in magenta. Each line represents one neuron.

Next, we constructed cumulative distributions from events pooled across cells and compared them with the two-sample Kolmogorov–Smirnov test. Because events from the same cell are not independent, our conclusions on the effect of serotonin were driven from the per-cell medians compared with the Wilcoxon signed-rank test described above. The pooled median amplitude suggests that serotonin shifts the cumulative amplitude distribution to smaller values (control: n = 2840 events; 5-HT: n = 1880 events; K-S test < 0.0001, **Fig. 8E**). The pooled median IEI suggests that serotonin shifts the cumulative distribution toward longer intervals (control: n = 2829 intervals; 5-HT: n = 1869 intervals; K-S test = 0.0002, **Fig. 8F**). Raster plots showing all the events detected per cell are shown in **Fig. 8G**. Together, our data suggest that serotonin leads to a small but significant reduction in the overall median frequency of mEPSCs to NPY neurons.

### Serotonin does not influence the amplitude and the frequency of miniature inhibitory inputs to NPY neurons

Next, we held the cell at -41mV to better visualize mIPSCs (**Fig. 9A**). We found that serotonin heterogeneously influenced the amplitude, IEI, and frequency of miniature inhibitory inputs. Statistical analysis of the combined data did not show any statistical difference in the median amplitude (control *vs.* 5-HT: 14.42 ± 5.57 pA *vs.* 12.48 ± 3.39 pA, mean ± SD of per-cell median amplitude, Wilcoxon signed-rank test p = 0.43. **Fig. 9B**) and median IEI (control *vs.* 5-HT: 1.91 ± 0.89 s *vs.* 2.86 ± 1.99 s, mean ± SD of per-cell median IEI, Wilcoxon signed-rank test p = 0.32. **Fig. 9C**). A previous study suggested that serotonin leads to an enhancement in the frequency of inhibitory postsynaptic current in the IC^51^. Here, although the effect was heterogeneous, statistical analysis of the combined data did not show any difference between control and serotonin (control vs. 5-HT: 0.40 ± 0.19 Hz vs. 0.43 ± 0.39 Hz, mean ± SD of per-cell median overall frequency, Wilcoxon signed-rank test p = 0.90; **Fig. 9D**).

**Fig 9.**
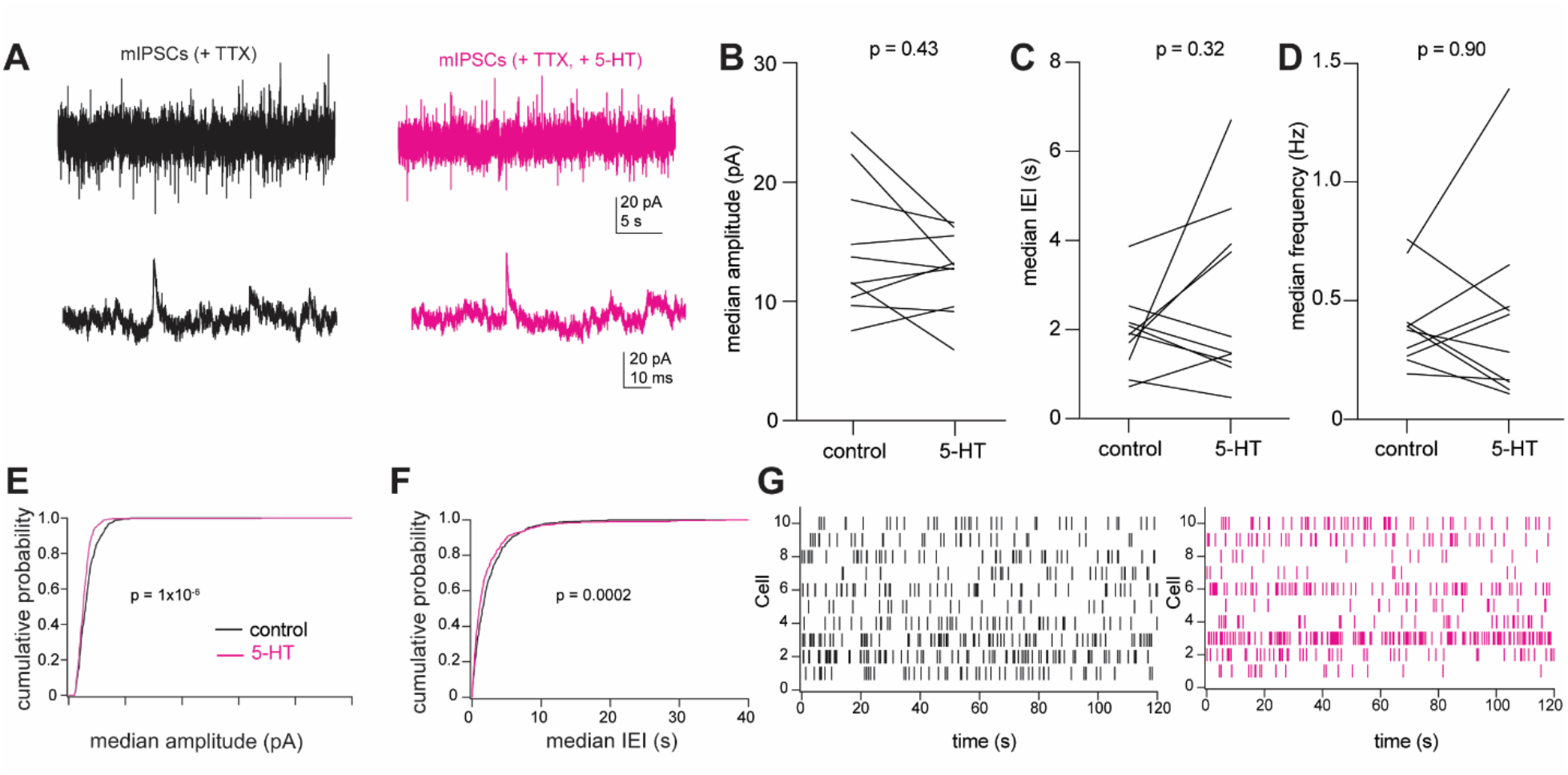
Serotonin does not influence the amplitude and the frequency of miniature inhibitory inputs to NPY neurons. (**A**) Representative traces of voltage clamp recordings showing miniature inhibitory postsynaptic currents (mIPSCs) before (black) and after (magenta) serotonin. (**B**) Graph showing that serotonin did not affect the median amplitude. (**C**) Graph showing that serotonin did not affect the median inter-event interval (IEI). (**D**) Graph showing that serotonin did not affect the overall median frequency. The Wilcoxon signed-rank tests are shown atop each plot. (**E**) Cumulative distribution plots suggest that serotonin shifts the cumulative amplitude distribution to smaller values. (**F**) Cumulative distribution plots suggest that serotonin shifts the IEI towards longer intervals. P values from a two-sample Kolmogorov–Smirnov test are shown in the figure. (**G**) Raster plots showing all the events detected across the 120 s of recordings. Control is represented in black and serotonin in magenta. Each line represents one neuron.

Events from the same cell are not independent, therefore, our conclusions on the effect of serotonin were driven by the per-cell medians compared with the Wilcoxon signed-rank test described above. However, as for mEPSCs, we constructed cumulative distributions from events pooled across cells and compared them with the two-sample Kolmogorov–Smirnov test. The pooled median amplitude suggests that serotonin shifts the cumulative amplitude distribution to smaller values (control: n = 484 events; 5-HT: n = 510 events; K-S test = 1×10^-6^, **Fig. 9E**). The pooled median IEI suggests that serotonin shifts the cumulative distribution toward longer intervals (control: n = 474 intervals; 5-HT: n = 501 intervals; K-S test = 0.0002, **Fig. 9F**). Raster plots showing all the events detected per cell are shown in **Fig. 9G**. Together, our data suggest that serotonin does not influence amplitude, IEI or frequency of mIPSCs inputs to NPY neurons.

### The intrinsic properties of NPY neurons do not differ between responsive and non-responsive cells

Across all cells recorded in this study, we found that 45 out of 71 NPY neurons were depolarized by serotonin. We next tested whether NPY neurons responsive to serotonin had overlapping or separable distributions of intrinsic physiological properties compared with NPY neurons that were not responsive to serotonin. To test that, we performed principal component analysis and combined six intrinsic physiological parameters that were acquired using hyperpolarizing and depolarizing currents steps: input resistance measured at the peak (R_peak_), input resistance measured at the steady state (R_ss_), resting membrane potential, voltage sag ratio, and spike frequency adaptation ratio measured with 5 and 10 spikes. Our data suggest that responsive and non-responsive neurons have largely overlapping distributions (**Fig.10A**). Using a K-means cluster analysis, which was set to identify two clusters (defined by the “elbow method”), we found that 37% of responsive cells and 31% of non-responsive cells were in cluster 1 and the remaining cells (63% and 69%, respectively) were in cluster 2 (**Fig.10B**). Our data suggest that although a proportion of NPY neurons do not express serotonin receptors, they do not differ in their intrinsic properties compared with NPY neurons responsive to serotonin. Next, we directly compared the intrinsic properties of responsive and non-responsive neurons. The input resistance measured at the peak or the steady state of the hyperpolarizing response was not statistically different between responsive and non-responsive neurons (R_peak_: 278.8 ± 168.9 MΩ *vs*. 231.4±125.6 MΩ, Welch’s t test, p =0.18, **Fig. 10C**. R_ss_: 315.7 ± 190.7 MΩ *vs.* 282.2 ± 178.2 MΩ, Welch’s t test, p= 0.46, **Fig. 10D**). The resting membrane potential was more depolarized in responsive cells (RMP: -66.58 ± 3.48 mV *vs*. -69.04 ± 3.69 mV, Welch’s t test, p= 0.008, **Fig. 10E**). Both responsive and non-responsive neurons exhibited moderated sag ration when injected with a hyperpolarizing current suggesting low expression of I_h_ and that was not different among groups (sag ratio: 0.91 ± 0.09 *vs*. 0.88 ± 0.18, Welch’s t test, p= 0.41, **Fig. 10F**). The spike frequency adaptation ratio measured with 5 and 10 spikes was not different between groups (SFA5: 1.5 ± 0.77 *vs*. 1.9 ± 1.4, Welch’s t test, p= 0.15, **Fig. 8G**. SFA10: 1.70 ± 0.43 *vs*. 2.12 ± 2.09, Welch’s t test, p= 0.33, **Fig. 8G**). These data suggest that although a proportion of NPY neurons are not responsive to serotonin, they cannot be subdivided into a different cluster, and the populations do not differ in their intrinsic physiological properties.

**Figure 10.**
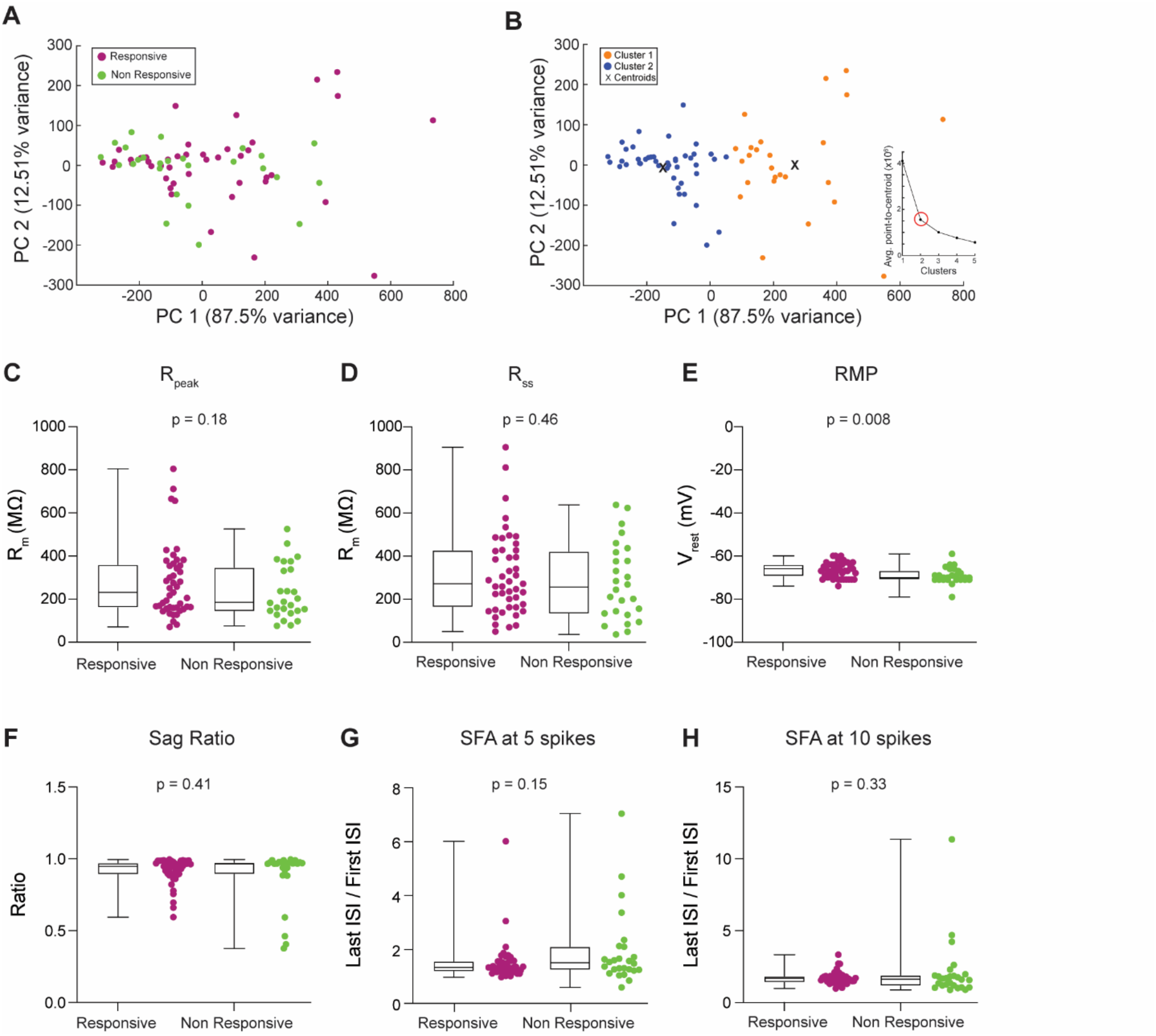
Principal component analysis does not differentiate between responsive and non-responsive NPY neurons. **(A)** Principal component analysis (PCA) showed that responsive (magenta) and non-responsive (green) neurons largely overlap. (**B**) K-means clustering analysis identified two clusters of neurons from the PCA data (orange and blue dots). Both clusters contained both responsive and non-responsive cells: 37% of responsive cells and 31% of non-responsive cells were in cluster 1 and the remaining cells 63% of responsive cells and 69% of non-responsive cells were in cluster 2. The number of clusters used for analysis was determined using the “elbow” method, which showed that adding a third cluster did little to improve separation between cluster centroids (inset graph). Comparison of the intrinsic physiological properties between responsive and non-responsive cells: (**C**) input resistance measured at the peak. (**D**) input resistance measured at the steady state. (**E**) resting membrane potential. (**F**) voltage-dependent sag ratio. (**G**) spike frequency adaptation ratio with 5 spikes. (**H**) spike frequency adaptation ratio with 10 spikes. The α values from Welch’s t tests are shown atop each plot.

## Discussion

Here we show that serotonin evokes long-lasting depolarization and increased firing rate in NPY neurons. In addition, serotonin also leads to sustained inward currents. By combining selective serotonin receptor antagonist pharmacology and in situ hybridization, we found that this depolarization is largely mediated by 5-HT2_A_ and 5-HT2_C_ serotonin receptors. We also found that serotonin can lead to an increase in the overall median frequency of mEPSCs in NPY neurons but does not affect the median frequency of mIPSCs. Together, our data reveal a neuromodulatory mechanism that can drive enhanced excitability in NPY neurons. Serotonin modulation of NPY neurons likely influences how these neurons encode sound processing. Because NPY neurons are principal GABAergic neurons, serotonin modulation of NPY neurons is poised to influence downstream targets.

### Serotonin depolarizes NPY neurons by activating 5-HT2_A_ and 5-HT2_C_ receptors

Combining receptor pharmacology and in situ hybridization, we found that serotonin depolarizes NPY neurons primarily by activating 5-HT2_A_ and 5-HT2_C_ receptors. Both receptors are highly expressed in the brain, and their subcellular localization differs across brain regions. For example, 5-HT2_A_ can be expressed in apical dendrite shafts near the pyramidal cell soma^52,53^ or in dendrites in the prefrontal cortex^54^. Similarly, 5-HT2_C_ subcellular location has been confirmed by electron microscopy studies to be present in the somatodendritic compartment^55^ as well as axon terminals^56^. With the data provided here, we cannot conclude the subcellular localization of serotonin receptors in NPY neurons. However, we carefully placed our puffer pipette near the cell body, which might suggest the receptors are near the somatodendritic compartment. Interestingly, although our in situ hybridization data suggest that *Htr7* is also expressed by *Npy* neurons, pharmacological blocking of this receptor did not alter the serotonin-evoked depolarization. One possibility is that 5-HT7 receptors are expressed in distal dendrites and were not targeted by the serotonin puff application, although in other brain regions 5-HT7 has been shown to be present in the soma^45^. Alternatively, the difference in receptor kinetics may explain the lack of contribution from 5-HT7 in our experiments. 5-HT2_A_ and 5-HT2_C_ are G_q/11_ G-coupled receptors, while 5-HT7 receptors signal through G_s_ and cAMP, and the resulting change in membrane potential develops over tens of seconds. Future studies will be important to determine if and how the 5-HT7 receptor contributes to serotonin modulation in the IC.

NPY neurons co-express GABA and NPY^23^. The synaptic release of NPY requires a large presynaptic depolarization since neuropeptides are released through the exocytosis of dense-core vesicles^57^. Therefore, in addition to influencing GABA release, serotonergic effects may be amplified by correlated effects on NPY signaling. This is of great interest to understanding neuromodulatory circuits in the IC because our group showed that NPY signaling reduces recurrent excitation in the IC by inhibiting glutamatergic neurons that express the NPY Y1 receptor^23,27^. Therefore, the combination of these two neuromodulatory signals may enhance inhibition in the IC, likely influencing how auditory processing is encoded and transmitted to the thalamocortical system.

### Serotonergic modulation of miniature excitatory postsynaptic currents

Our data show that serotonin reduces the median overall frequency of mEPSCs to NPY neurons. We previously showed that glutamatergic neurons in the IC express the 5-HT1_A_ and 5-HT1_B_ serotonin receptors, which are G_i/o_ G-protein-coupled inhibitory serotonin receptors^20^. Therefore, one possibility is that the decrease in the median overall frequency of mEPSCs could be due to activation of these receptors in local IC glutamatergic neurons, leading to decreased glutamatergic transmission. However, in addition to being rich in local circuits^58–61^, the IC also integrates inputs from cortical pyramidal cells, which have been shown to express serotonin receptors, as well as fusiform cells in the cochlear nucleus, which are modulated by serotonin^40,41,62,63^. Presynaptic serotonin receptors can modulate synaptic transmission in a pathway- and receptor-dependent manner. In the DCN, serotonin signaling enhances multisensory input from parallel fibers while decreasing input from auditory nerve fibers^64^. In the basal ganglia, serotonin inhibits GABAergic transmission from the indirect pathway medium spiny neurons but not the direct pathway. In future studies, we will determine whether serotonin modulates synaptic transmission in the IC in a pathway-dependent manner^65^.

### Serotonin modulation of NPY neurons and possible influence on sound processing

Serotonergic input to the IC has been proposed to support a feedback mechanism: the valence of a social interaction is relayed back to the IC and shapes how its neurons encode sound^66–68^. For example, the presence or absence of a female can influence how many serotonergic neurons are activated, likely affecting serotonin release in the IC^67^. Serotonin affects IC sound processing in complex sounds such as vocalizations and frequency-modulated sweeps and heterogeneously modulates the frequency tuning and spike timing of IC neurons ^16,17,61,62^. As a centralized neuromodulatory system, serotonin’s net effect depends on which serotonin receptor subtypes are expressed by distinct classes of neurons. Here, we found that most of the depolarization and increased firing rate serotonin induces in NPY neurons is due to activation of 5-HT2_A_ and 5-HT2_C_ serotonin receptors.

A previous study showed that application of the 5-HT2_C_ agonist increased the number of spikes in response to sound^17^. This led the authors to hypothesize that glutamatergic IC neurons express the 5-HT2_C_ receptor and that it is likely not expressed by inhibitory neurons. In contrast, our data suggest that NPY neurons, a class of GABAergic neurons, express 5-HT2_C_. In our previous study, we also found that the percentage of GABAergic neurons expressing 5-HT2_C_ is higher than in glutamatergic neurons^20^. However, ∼15% of glutamatergic neurons in the central nucleus can also express 5-HT2_C_, which could explain why in vivo studies found an overall increase in action potentials with the 5-HT2_C_ agonist. To our knowledge, no study has used a 5-HT2_A_-selective agonist to determine the effect of this receptor on IC sound responses. However, a previous brain slice study showed that 5-HT2_A_ receptor activation increases IPSCs in the IC^51^. This fits with our finding that 5-HT2_A_ activation excites NPY neurons, which are likely to contribute to enhanced inhibition. Future studies could use optogenetic tagging to identify and record specific neuron classes in vivo to determine how serotonin shapes sound processing across distinct cell types. Because the serotonergic system is so complex, knowing which cell types and receptors are involved is essential for understanding how this feedback shapes auditory information before it reaches the thalamocortical system.

### Not all NPY neurons are responsive to serotonin: what is the contribution to IC cell type classification?

Our group previously used a multifaceted approach to classify NPY as a class of GABAergic neurons in the IC^23,28^. In addition to sharing the same neuropeptide expression, NPY neurons have a stellate morphology and similar intrinsic physiological properties. To date, NPY is the only reliable marker for a class of GABAergic IC neurons. Here, we show that serotonin receptor expression is not uniform across NPY neurons, with ∼50% of NPY neurons expressing at least one subtype of the serotonin receptors tested here or a combination of them.

We performed PCA to determine whether response to serotonin alone would be enough to subdivide NPY neurons into different clusters. Our data show that NPY neurons responsive to serotonin had largely overlapping distributions compared with non-responsive neurons. Direct comparisons of intrinsic properties also showed no statistical differences. These data suggest that serotonin receptor expression alone may not be enough to distinguish classes of NPY neurons. Identifying other molecular markers expressed by NPY neurons, in combination with serotonin receptors, will likely be key to subdividing these neurons into subgroups, as previously shown in the cortex^71^.

Our previous study and a recent single-cell transcriptome analysis showed that *Npy* is expressed by a larger population of GABAergic neurons than previously predicted. This is likely because *Npy* expression is dynamic and influenced by external factors. For example, in the hypothalamus, *Npy* expression is altered by food restriction, and in the lateral olivocochlear neurons, the number of efferent neurons expressing NPY is increased after noise exposure. Here, we used the NPY-hrGFP mouse line, in which hrGFP expression is under the transcriptional control of *Npy*. Therefore, the cells we targeted for recording were likely expressing NPY at the time of the experiments. However, other GABAergic neurons that could potentially express NPY in response to the specific stimuli were not included in our dataset. Future studies will be important to determine how to subdivide NPY neurons and what functional differences exist between those that express serotonin receptors and those that are not modulated by serotonin.

### Functional implications of serotonin modulation of NPY neurons

Neuromodulators are major targets for understanding how changes in neuronal circuits can result in pathologies, because they are excellent targets for intervention, as they can influence excitability without directly altering basic neural functions. Serotonin modulation of NPY neurons may help to understand how some auditory disorders lead to hyperexcitability in the IC. Dysfunction in the serotonergic system, either due to changes in serotonin release or decreased expression of excitatory serotonin receptors on NPY neurons, could increase IC circuit excitability by reducing GABA and NPY release. Many central auditory disorders are characterized by changes in excitability that favor excitation, for example, auditory hyperexcitability in autism spectrum disorders, tinnitus, and age-related hearing loss^72–75^. In future studies, we will determine whether serotonin modulation of NPY neurons can influence central auditory disorders and sound processing.

## Acknowledgments

This work was supported by National Institutes of Health Grants R01 DC023215-01A1 (MAS), R00 DC019415 (MAS), and the Hearing Health Foundation (MAS). We thank Dr. Brian Brigham for feedback on statistical analysis. We thank Dr. Audrey Drotos, Dr. Sue Moenter, and Elie Huez for constructive discussions and feedback on the manuscript. We also thank all the members of the Silveira Lab for constructive feedback on the project and Karen Galindo for initial troubleshooting of the RNA scope.

## Author Contributions

WFC and MAS conceived and designed the research. WFC, MRC, ZN, SN, and MAS performed experiments. All authors analyzed data and interpreted the experimental results. WFC and MAS wrote the initial draft of the manuscript. WFC and MAS prepared figures. All authors revised, edited, and approved the final version of the manuscript.

## Declaration of generative AI and AI-assisted technologies in the manuscript preparation process

The authors used Anthropic’s Claude to improve manuscript analysis. The authors reviewed and edited the output as needed and take full responsibility for the content of the article.

